# Functional adaptation of HRG1 as an intestinal heme transporter

**DOI:** 10.64898/2026.11.28.769919

**Authors:** Xiaojing Yuan, Audrey Belot, Indira Bhattacharya, Sandeepan Ghosh, Xuedi Zhang, Caitlin Hall, Xiang Xue, Nupur Das, Tamika K. Samuel, Rini Pek, Sohini Dutt, Tamara Korolnek, Hongying Tian, Ian H. Mather, James F. Collins, Satoru Otsuru, Jason R. Spence, Yatrik M. Shah, Iqbal Hamza

**Affiliations:** Center for Blood Oxygen Transport and Hemostasis, Department of Pediatrics, School of Medicine, University of Maryland, Baltimore, Maryland, USA; Department of Animal and Avian Sciences, University of Maryland, College Park, Maryland, USA; Department of Molecular and Integrative Physiology, Department of Internal Medicine, Division of Gastroenterology, University of Michigan, Ann Arbor, Michigan, USA; Department of Orthopedics, School of Medicine, University of Maryland, Baltimore, Maryland, USA; Food Science & Human Nutrition Department, University of Florida, Gainesville, Florida, USA; Department of Internal Medicine, Division of Gastroenterology and Hepatology, University of Michigan Medical School, Ann Arbor, USA

**Keywords:** Anemia, Nutrition, Iron, Heme, Transport

## Abstract

Iron deficiency is the most prevalent nutritional disorder in the world, yet the mechanism underlying absorption of dietary heme, the most bioavailable form of iron, has remained unresolved. Here we show, using yeast, *Caenorhabditis elegans*, human intestinal organoids, and genetically-engineered mice, that HRG1/SLC48A1 is a conserved, oligomeric membrane transporter responsible for heme uptake across apical enterocyte membranes. HRG1 dynamically traffics between endo-lysosomal compartments and the apical plasma membrane via C-terminal sorting motifs. In both human and mouse intestines, HRG1 is enriched at the villus tip and induced by heme exposure. Loss of HRG1 impairs intestinal heme absorption in male mice and attenuates transcriptional programs regulating heme and iron metabolism. These findings identify HRG1 as a dual-function heme transporter that enables both, intestinal absorption of dietary heme and macrophage-mediated recovery of circulating heme, providing a unifying model for how ancient pathways are repurposed to sustain systemic iron balance.

## INTRODUCTION

Iron is an essential micronutrient required for diverse biological processes, including oxygen transport, DNA synthesis, and cellular signaling^1^. Iron deficiency, the leading nutritional disorder worldwide, affects more than two billion people and is a primary cause of anemia^2^. Because excess labile iron is toxic, iron uptake and utilization are tightly regulated^3^. Humans require ∼25 mg of iron daily, much of which is absorbed in the intestine through known transporters such as divalent metal transporter 1 (DMT1)^4,5^. However, non-heme dietary iron is poorly absorbed due to low solubility and sequestration by dietary inhibitors such as phytates and phosphates. In contrast, heme (iron-protoporphyrin IX) provides a highly bioavailable source of iron, accounting for up to two-thirds of total dietary iron assimilation in individuals consuming meat^6,7^. Heme remains soluble under physiological conditions in the intestine and is less affected by dietary components^8,9^. Despite the clear importance of dietary heme to iron nutriture in humans, molecular mechanism mediating its transport across enterocyte remains unresolved^10,11^.

Studies from several decades ago established that heme is absorbed in the intestine via an active, energy-dependent, and inducible process requiring a transporter or receptor on the apical surface of enterocytes^12–15^. Early imaging in dog and rat intestines revealed heme accumulation in apical endosomes of intestinal epithelial cells^16–18^, and biochemical evidence indicated a receptor- or transporter-mediated process that was pH-dependent, saturable, and through a distinct pathway^13,19–22^. Heme carrier protein 1 (HCP1) was initially proposed as a heme importer^23^, but subsequent work revealed it to be a high-affinity folate transporter^23,24^. Other candidates such as BCRP and OATPs have broad substrate spectra and lack direct physiological evidence of heme transport^25–28^. Thus, the identity of the intestinal heme importer has remained elusive^10,11^.

The heme auxotroph *Caenorhabditis elegans* enabled the discovery of the first metazoan heme importer, <u>H</u>eme-<u>R</u>esponsive <u>G</u>ene 1 (HRG-1)^29,30^. In mammals, HRG1/SLC48A1 is indispensable for heme-iron recycling in macrophages, and its loss leads to pathological heme accumulation and hemozoin crystal formation in reticuloendothelial macrophage lysosomes - an unexpected detoxification strategy in mammals^31,32^. *Hrg1*-KO mice exhibit defective erythroid maturation and rely on high dietary iron to survive ^32,33^. In addition, combined loss of HRG1 and partial loss of the intracellular heme-degrading enzyme HMOX1 is lethal^32^. Strikingly, *C. elegans* homologs CeHRG-1 and CeHRG-4 mediate intestinal heme uptake^34^, prompting the question of whether mammalian HRG1 does the same. Here, using yeast, worms, intestinal organoids, and mice, we reveal that HRG1 is a dual-function heme transporter essential for both macrophage recycling and intestinal absorption. This dual localization reflects a mammalian innovation: dynamic compartmentalization of HRG1 enables precise regulation of heme flux across physiologically distinct barriers.

## RESULTS

### HRG1 topology, molecular organization, substrate specificity, and heme transport function

In silico topology predictions using DeepTMHMM^35^, MemBrain 3.1^36^, and AlphaFold^37,38^ predict that human HRG1 (hHRG1) contains four complete transmembrane helices with cytoplasmically oriented N- and C-termini (**Figure 1a**, **Extended Data Figure.1a**). AlphaFold structural predictions identify a heme-binding pocket formed between the transmembrane helices, in which the heme macrocycle is positioned in an unstrained, planar conformation. Heme is cradled within a hydrophobic pocket, and its propionate side chain is stabilized by positive charges.

**Figure 1.**
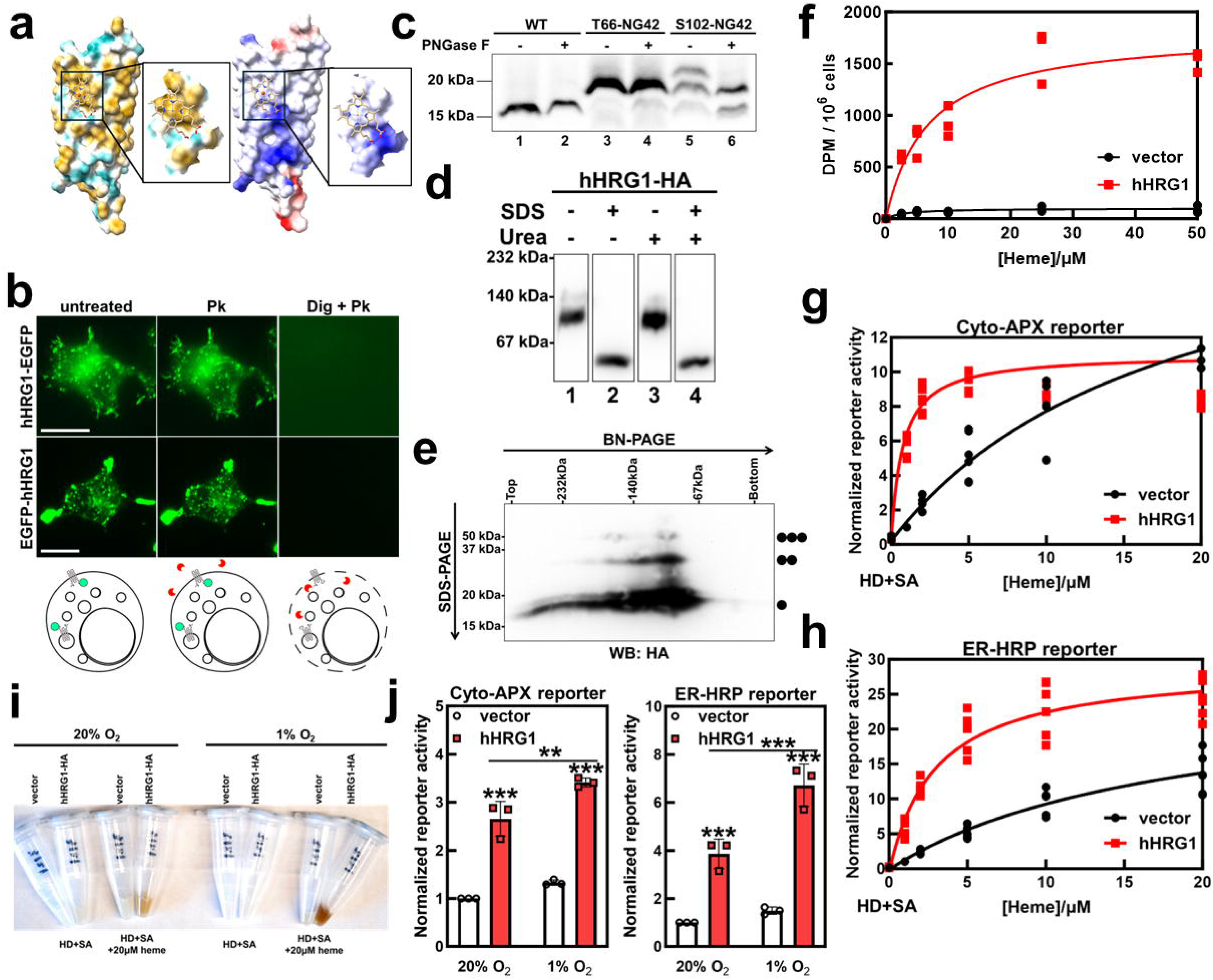
hHRG1 is a multimeric, high-affinity heme transporter. **(a)** Surface representations of the AF3-predicted human HRG1-heme complex colored by hydrophobicity (left) or electrostatic potential (right). Enlarged views highlight the predicted heme-binding pocket, where the heme macrocycle is surrounded by a hydrophobic environment and the propionate side chains are positioned near positively charged regions, revealing potential contacts that may stabilize heme binding. **(b)** Fluorescence protease protection assays in transfected HEK293 cells treated with digitonin and proteinase K. EGFP tagged to both the amino and carboxyl-termini of hHRG1 were protected from solely proteinase K treatment, indicating both the amino and carboxyl-termini are cytoplasmic. Scale bar 10 μm. **(c)** Immunoblot of HEK293 cells transiently expressing hHRG1-HA wild-type (WT) and mutants with a 42 amino acid native glycosylation loop (NG42) inserted into either the T66 (cytoplasmic) or S102 (exoplasmic) site of hHRG1 expressed in HEK293 cells. Cellular extracts were treated with peptide N-glycosidase F (PNGaseF) at 37°C for 1 h before being subjected to SDS-PAGE. Expression of hHRG1-HA was detected by anti-HA antibody. **(d)** HEK293 cells were transiently transfected with hHRG1-HA construct. After 40 h, soluble extracts of the cells were prepared by lysis in a buffer containing 1% digitonin, denatured with 1% SDS or 4M urea on ice for 30 minutes, analyzed by BN-PAGE, and immunoblotted with anti-HA antibody. hHRG1 migrated in a ∼100kD SDS-sensitive complex, which was dissociated into a smaller complex by SDS pretreatment. **(e)** 2-D BN/SDS-PAGE of HEK293 cells transiently expressing hHRG1-HA. Section from 440kD to the bottom of BN-PAGE gel was analyzed by SDS-PAGE. The ∼100kD hHRG1 containing complex from BN-PAGE was dissociated and migrated at 17kD, 34kD and 51kD on SDS-PAGE, corresponding to the size of hHRG1 monomer, dimer and trimer, respectively. **(f)** [^55^Fe] heme uptake assay was assayed in W303 *S. cerevisiae* transformed with pYES-DEST52 vector or hHRG1-HA constructs. Transformed yeast samples were incubated with [^55^Fe] heme from 0 μM to 50 μM and quenched after 30 minutes incubation at 30°C or at 4°C. [^55^Fe] heme uptake was determined by subtracting the DPM values for samples at 4°C from the samples at 30°C. hHRG1-HA expressed in *S. cerevisiae* mediated uptake of [^55^Fe] heme at an apparent Km of 6.77 μM. DPM: disintegrations per minute. Data plotted from three independent biological experiments. **(g)** and **(h)** hHRG1 is a high-affinity heme transporter. Labile heme levels in the cytoplasm and the endoplasmic reticulum (ER) in transfected HEK293 cells were determined by co-expressing **(g)** cyto-APX and **(h)** ER-HRP reporters, respectively. Data plotted from six independent biological experiments. **(i)** Pellet of HEK293 cells transfected with empty vector or hHRG1-HA grown with HD + SA + 20µM heme under normoxia (20% O_2_) or hypoxia (1%O_2_) conditions. Transfected cells were cultured in HD + SA media for 24 h, then replaced with HD + SA + 20µM heme and cultured for 16 h. **(j)** Labile heme levels in the cytoplasm and ER compartment of transfected HEK293 cells grown under normoxia (20% O_2_) or hypoxia (1% O_2_) conditions. Transfected cells were cultured in HD + SA media for 24 h, then replaced with HD + SA + 1µM heme and cultured for 16 h. HD: heme-depleted, SA: succinylacetone. Error bars indicate the standard error of the mean (SEM) from three independent biological experiments. * *p* < 0.05; ** *p* < 0.01; *** *p* < 0.001.

Prior studies, however, suggested that HRG1 comprises multiple half-transmembrane segments and an extracellular C-terminus^39^, a topology that would place the C-terminal sorting motifs not within the cytoplasm. This model was difficult to reconcile with the presence of conserved tyrosine- and acidic-dileucine-based motifs in the HRG1 C-terminus, which are characteristic of cytoplasmic sorting signals. To resolve this discrepancy, we performed fluorescence protease protection (FPP) assays^40^ and glycosylation mapping. HEK293 cells expressing N- or C-terminal EGFP-tagged hHRG1 were treated with proteinase K in the presence or absence of digitonin. EGFP fluorescence was lost only when the plasma membrane was permeabilized by digitonin (**Figure 1b**), demonstrating that both termini face the cytoplasm. FPP analysis of *C. elegans* HRG1 homologs (CeHRG-1, CeHRG-4) revealed identical topologies (**Extended Data Figure 1b**), indicating that the cytoplasmic orientation of the C-terminus is conserved among HRG1 family members. This orientation is important because it places the C-terminal sorting motifs in the cytoplasm, where they can interact with intracellular membrane-trafficking machinery.

To map cytoplasmic and luminal loops, a 42-amino-acid native glycosylation site (NG42)^41^ was inserted into cytoplasmic (C1, T66) and exoplasmic (E2, S102) loops of hHRG1. Because N-linked glycosylation occurs on the luminal/extracellular side of membrane proteins, acquisition of a glycan-dependent molecular-weight shift provides an independent readout of loop orientation. N-glycosylation-dependent molecular weight shift occurred only in the E2 (S102-NG42) mutant and was abolished by peptide N-glycosidase F treatment (**Figure 1c**), placing the E2 loop on the exoplasmic side and supporting the predicted four-transmembrane topology. Together with the FPP results, these data establish a topology in which both termini of HRG1 face the cytoplasm.

Consistent with earlier observations, HRG1 migrated as both monomers and higher-order oligomers by SDS-PAGE^30^. To determine whether the higher-order species represented detergent-sensitive protein complexes under native conditions, Blue native PAGE (BN-PAGE) of hHRG1-HA from HEK293 cells revealed a complex migrating at ∼99 kDa (**Figure 1d**, **Extended Data Figure 1c**), corresponding to a ∼55 kDa potential homotrimer after applying a membrane protein correction factor of 1.8^42^. The complex dissociated into monomers upon SDS treatment (**Figure 1d**, **e**), indicating detergent-sensitive oligomerization. Thus, hHRG1 can assemble into a detergent-sensitive oligomeric complex under native membrane conditions.

Functional uptake assays demonstrate that hHRG1 mediates heme transport. In Saccharomyces cerevisiae, hHRG1 expression increased [^55^Fe]heme uptake more than 10-fold, with an apparent K_m_ of 6.77 ± 3.37 µM (**Figure 1f**). In HEK293 cells, transient co-transfection of hHRG1 with either a cytosolic (cyto-APX) or an ER-targeted (ER-HRP) genetically-encoded heme peroxidase reporter produced dose-dependent activation of the reporter by heme^43^, indicating that hHRG1 expression increased cellular heme content (**Figure 1g**, **h**). Together with the yeast uptake assay, these results show that hHRG1 expression increases both heme uptake and heme availability within intracellular compartments.

Hypoxia markedly enhanced hHRG1-mediated heme uptake in HEK293 cells (**Figure 1i**, **j**) without altering total hHRG1 protein abundance (**Extended Data Figure 1d**). This increase therefore cannot be explained by higher hHRG1 expression and instead likely reflects hypoxia-induced changes in the cellular environment that favor HRG1-dependent heme acquisition. Heme transport occurred over a broad pH range but was most efficient under mildly acidic conditions (pH 5.0–6.5), consistent with prior reports of pH-dependent heme uptake^44,45^ (**Extended Data Figure 1e**).

To evaluate substrate specificity, HEK293 cells expressing hHRG1 were incubated with heme, protoporphyrin IX (PPIX), hematoporphyrin (HP) ^46^, or vitamin B_12_. HRG1 expression facilitated uptake of heme and both porphyrin analogs but not vitamin B_12_ (**Extended Data Figure 1f-h**), consistent with the AlphaFold-predicted heme-binding pocket (**Figure 1a**). Although HRG1 lacks the canonical heme-binding motifs found in other heme-binding proteins, the predicted pocket geometry offers a plausible structural explanation for its exclusion of the larger, non-planar B12 corrinoid. Collectively, these results establish that hHRG1 is a cytoplasmically-oriented, oligomeric heme transporter that selectively imports heme and structurally related porphyrins^30,47^.

### The C-terminus controls HRG1 localization and trafficking dynamics

Both hHRG1 and CeHRG-1 contain tyrosine- and acidic dileucine-based membrane-sorting motifs in their C-termini, which are absent in CeHRG-4 (**Extended Data Figure 1a**)^48^. These motifs are characteristic of cytoplasmic sorting signals that can recruit adaptor proteins and regulate membrane-protein trafficking between the plasma membrane, endosomes, and lysosomes. The distinct C-terminal sequences of HRG1 family members therefore provide a potential mechanism for directing these related transporters to different membrane compartments.

Time-lapse, live-cell imaging using spinning-disk confocal microscopy revealed that hHRG1 localizes to LAMP1-positive endo-lysosomal vesicles that dynamically traffic between the plasma membrane and intracellular compartments with retrieval times under 40 seconds (**Figure 2a**, **Extended Data Figure 2a, Supplementary Video 1**). Thus, the intracellular and plasma-membrane pools of hHRG1 are not static or mutually exclusive. Instead, hHRG1 continuously cycles between these compartments, providing a mechanism by which a protein predominantly detected in intracellular vesicles can nevertheless transiently access the plasma membrane.

**Figure 2.**
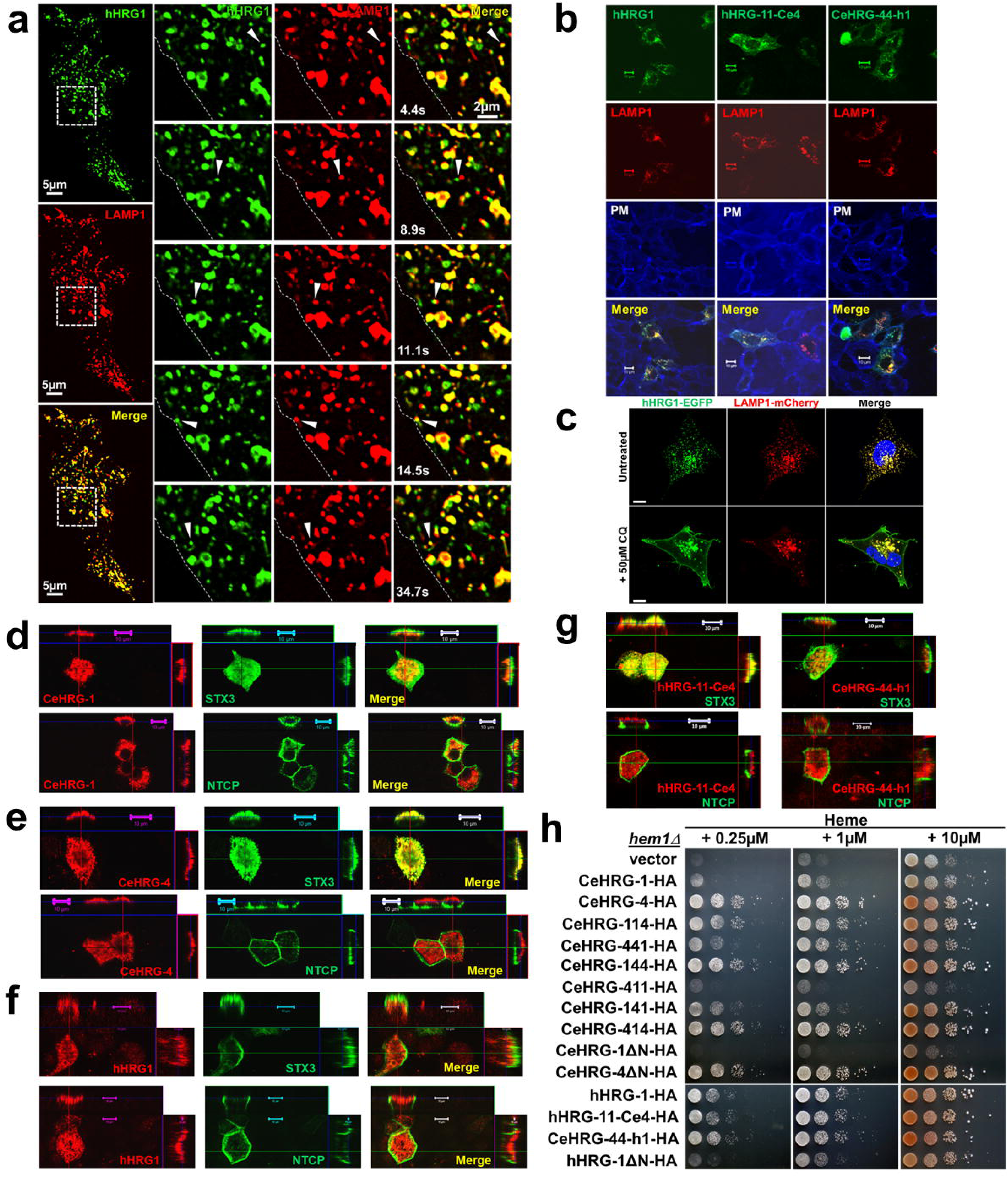
Intracellular trafficking of HRG1 proteins is directed by their cytoplasmic C-termini. **(a)** hHRG1-EGFP (green) expressed in HEK293 cells show rapid trafficking to and from the plasma membrane (dashed line). The lysosomal marker LAMP1-mCherry (red) co-localizes with hHRG1-EGFP. Time-lapse images were acquired in live cells by spinning disk confocal microscopy. Arrowheads mark the movement of an hHRG1 containing vesicle. **(b)** The C-terminal domains of hHRG1 and CeHRG-4 determine protein localization in HEK293 cells. hHRG1 co-localizes with the LAMP1-EYFP and CeHRG-4-ECFP co-localizes with plasma membrane (PM) marker wheat germ agglutinin (WGA). The chimera CeHRG-44-h1-ECFP, with N terminal and transmembrane regions of CeHRG-4 and a C-terminal region of hHRG1, co-localizes with LAMP1-EYFP. hHRG11-Ce4-ECFP, with N-terminal and transmembrane regions of hHRG1 and the C-terminal region of CeHRG-4 colocalizes with WGA. **(c)** HEK293 cells were transfected with hHRG1-EGFP and LAMP1-mCherry and treated with 50µM CQ. Treated cells showed enlarged vesicles and increased hHRG1-EGFP localization on the plasma membrane. MDCK-II cells were co-transfected with **(d)** CeHRG-1-HA, **(e)** CeHRG-4-HA, and **(f)** hHRG1-HA with Syntaxin-3-EGFP (apical marker) or NTCP-EGFP (basolateral marker). hHRG1 localized to a sub-apical compartment in polarized MDCK-II cells. HRG1s were visualized by immunofluorescence staining the HA epitope (red) and the cell membrane markers are shown in green. STX3: syntaxin-3 **(g)** hHRG-11-Ce4 (red, first panel)) colocalizes with the apical marker Syntaxin-3 (green) in polarized MDCK-II cells, similar to the localization of CeHRG-4 (second panel). The localization of CeHRG-44-h1 is altered by replacing the C-terminus with the hHRG1 C-terminal tail. **(h)** Swapping the C-terminus of hHRG-1 or CeHRG-4 do not alter the heme dependent growth in *hem1*Δ yeast. Chimeras of hHRG1 and CeHRG-4 show similar activity with switched C-terminal tails. Scale bar: 10 μm for all images unless otherwise specified.

To identify structural elements governing localization and function, HRG1 proteins were divided into three modules, the N-terminus, four transmembrane domains (TMDs), and the C-terminus. Chimeric constructs were generated by interchanging the modules between hHRG1, CeHRG-1, and CeHRG-4 (**Extended Data Figure 2b, 2c**). hHRG1 and CeHRG-1 co-localized with LAMP1, whereas CeHRG-4 localized to the plasma membrane (**Figure 2b**, **Extended Data Figure 2d**)^30^. Substituting the hHRG1 C-terminus with that of CeHRG-4 (hHRG-11-Ce4) redirected hHRG1 to the plasma membrane, while the reciprocal chimera (CeHRG-44-h1) targeted the protein to lysosomal compartments. Similarly, swapping the C-termini of CeHRG-1 and CeHRG-4 reversed their localization patterns, whereas exchanging N-termini or TMDs had no effect (**Extended Data Figure 2d**). These results identify the C-terminus as the principal determinant of HRG1 membrane targeting. The ability of the C-terminal domain to redirect localization between closely related HRG1 proteins indicates that trafficking information is encoded primarily within their cytoplasmic tail.

Because tyrosine- and dileucine-based motifs mediate clathrin-dependent sorting^48^, we tested whether HRG1 trafficking involves this pathway. Treating HEK293 cells with chloroquine (CQ), an inhibitor of endosomal acidification and clathrin-mediated endocytosis^49^, caused hHRG1-EGFP to accumulate at the plasma membrane, concomitant with enlargement of LAMP1-positive vesicles (**Figure 2c**). CQ induced similar redistribution in HuTu-80 and HepG2 cells (**Extended Data Figure 2e**), confirming that hHRG1 cycles between endo-lysosomal and surface compartments via a clathrin-dependent route. CQ may also interfere with intracellular heme handling independent of its effect on trafficking; for example, in the *Plasmodium* parasite digestive vacuole, it disrupts hemozoin (heme crystal) formation^50^.

In polarized MDCK-II cells, CeHRG-4 co-localized with the apical marker syntaxin-3, whereas CeHRG-1 resided in sub-apical vesicles (**Figure 2d,e**)^30,34^. hHRG1 localized to both sub-apical vesicles and the apical plasma membrane (**Figure 2f**). This intermediate distribution further suggests that HRG1 localization represents a dynamic equilibrium between intracellular storage/retrieval compartments and the plasma membrane rather than a fixed destination. Swapping the C-termini of hHRG1 and CeHRG-4 reversed these distributions: hHRG-11-Ce4 localized apically with syntaxin-3, while CeHRG-44-h1 shifted below the apical surface (**Figure 2g**). Thus, the C-terminal domain governs polarized trafficking of HRG1 proteins.

Finally, we tested whether domain rearrangements affect heme transport. In *hem1*Δ yeast, expression of hHRG1, CeHRG-1, or CeHRG-4 restored heme-dependent growth (**Figure 2h**, **Extended Data Figure 2f**)^34^. Swapping C-termini or TMDs preserved activity, whereas exchanging or deleting N-termini significantly impaired rescue efficiency. Correspondingly, N-terminal modification reduced intracellular heme availability measured by *CYC1::lacZ* reporter assays (**Extended Data Figure 2g**)^34^. These findings demonstrate that the C-terminus determines HRG1 subcellular localization, while the N-terminus is essential for heme transport function.

### Humanized *C. elegans* model reveals functional conservation of HRG1 proteins

To establish an in vivo model for functional studies, we generated a *C. elegans* strain humanized for HRG1. The *C. elegans* genome encodes four HRG-1 paralogs, creating redundancy that limits analysis of individual genes^30,34^. To overcome this limitation, we generated a quadruple knockout (QKO) strain lacking all four HRG-1 paralogs using CRISPR/Cas9 (**Extended Data Figure 3a**). QKO worms displayed hypersensitivity to disruptions in heme homeostasis: RNAi depletion of *mrp-5*, the primary heme exporter required for intercellular heme trafficking^51^, caused severe heme-dependent embryonic lethality in this background (**Figure 3a**, **Extended Data Figure 3b, c**). Expression of CeHRG-1 or CeHRG-4 partially rescued this embryonic lethality. Ectopic expression of hHRG1 completely restored viability. Consistent with hHRG1 mediating heme uptake in this context, heme supplementation (200 µM) caused heme toxicity in transgenic worms expressing hHRG1. In contrast, the heme transport-defective hHRG1(H56A) mutant failed to rescue the lethality (**Figure 3a**, **Extended Data Figure 3c**). These results demonstrate that hHRG1 is functional in the *C. elegans* system.

**Figure 3.**
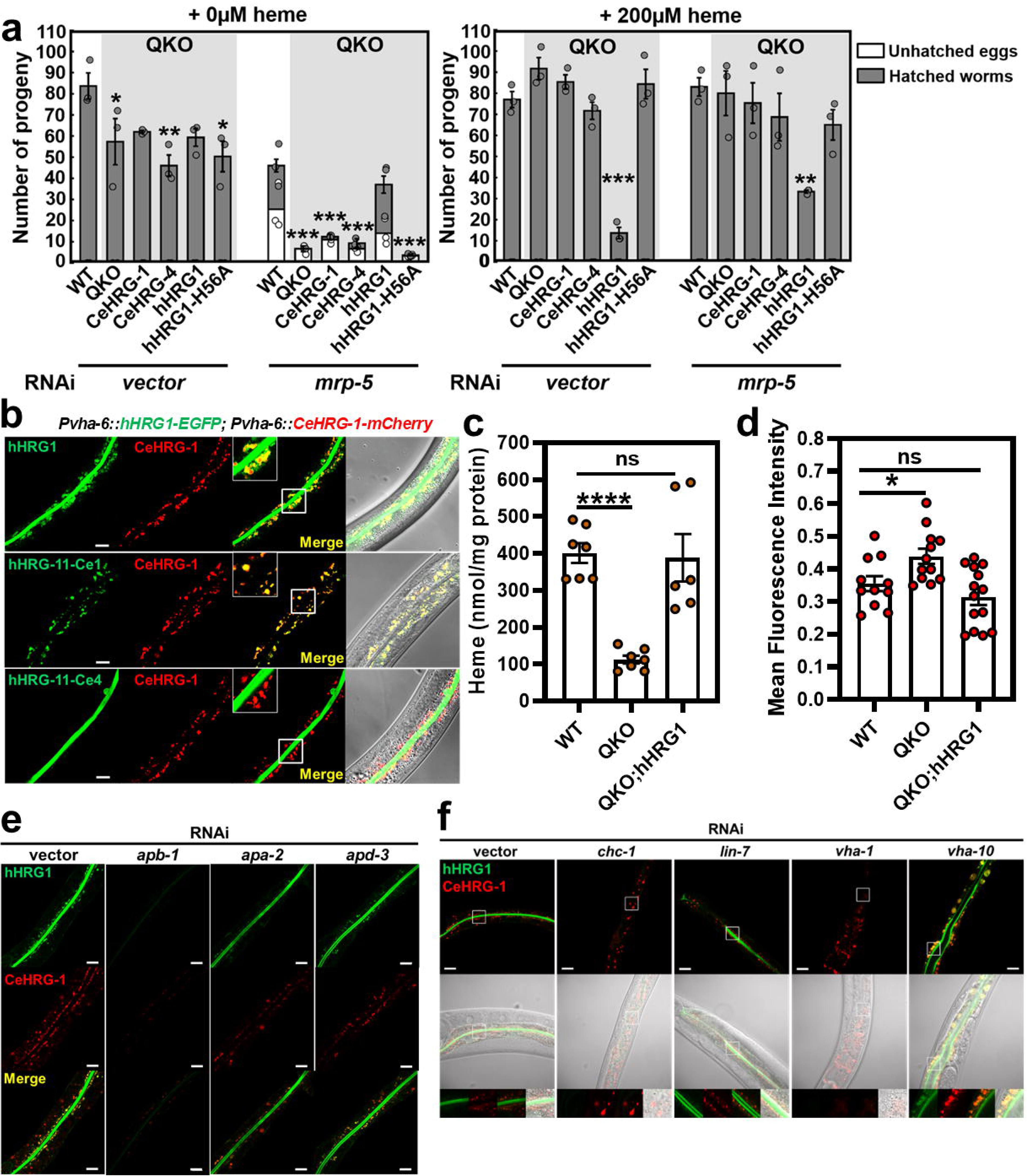
hHRG1 mediates intestinal heme absorption in a worm model. **(a)** Expression of hHRG1 in worms lacking all four HRG-1 homologs (QKO) fully rescued embryonic lethality caused by deficiency in heme uptake (data collected from the first day after worms reached adulthood). Shaded strains are all in QKO background. Graph represents the mean and SEM of three independent biological experiments. **(b)** Intestinal expression of hHRG1-EGFP in *C. elegans* showed that hHRG1 localizes to both the apical plasma membrane and endosomal vesicles. Inset of merged images shows colocalized hHRG1 (green) and CeHRG-1 (red) in yellow. **(c)** Expression of hHRG1 in QKO worms rescues total heme concentration to WT levels. Graph represents the mean and SEM of total heme content (nmol/mg protein) across three independent biological experiments (∼5000–7000 worms/sample). **** *p* < 0.0001 when compared to N2 worms (one-way ANOVA). **(d)** Expression of hHRG1 in QKO worms rescues ZnMP accumulation (represented as mean fluorescence intensity) to WT levels. Graph represents the mean and SEM of three independent biological experiments. Quantification plotted for *n* =11 worms for WT, *n* =12 worms for QKO and *n* =14 worms for QKO; hHRG1 combining three experimental replicates. * *p* < 0.05 when compared to N2 worms (one-way ANOVA). **(e)** RNAi depletion of adaptor complex (AP) subunits in *C. elegans* expressing hHRG1-EGFP and CeHRG-1-mCherry resulted in altered hHRG1 and CeHRG-1 expression and localization. **(f)** RNAi depletion of trafficking and endocytic proteins in *C. elegans* expressing hHRG1-EGFP and CeHRG-1-mCherry resulted in altered hHRG1 and CeHRG-1 expression and localization. Scale bar: 10 μm for all images unless otherwise specified. Error bars indicate SEM from three independent biological experiments. * *p* < 0.05; ** *p* < 0.01; *** *p* < 0.001.

The *C. elegans* intestine also served as a complementary in vivo system to confirm that the C-terminus-dependent, dual apical/vesicular localization established in mammalian cells is preserved within an intact, polarized epithelium in a living animal. Taking advantage of the optical transparency of *C. elegans*, we visualized hHRG1 localization in polarized intestinal cells. Consistent with MDCK-II data, hHRG1-EGFP driven by the intestinal promoter (*vha-6*) localized to both the apical plasma membrane and intracellular LAMP1/CeHRG-1-positive vesicles (**Figure 3b**). Membrane targeting was determined by the C-terminus as replacing the hHRG1 C-terminus with that of CeHRG-1 redirected it to endo-lysosomal compartments, whereas substitution with the CeHRG-4 C-terminus targeted it exclusively to the apical membrane (**Figure 3b**).

Having established that hHRG1 localizes to the apical plasma membrane in vivo, we next asked whether it functions cell-autonomously within the intestine, independent of potential confounding factors from systemic heme dysregulation in extra-intestinal tissues^52^. Using an intestine-specific loss- and gain-of-function strategy in the humanized *C. elegans* QKO background, we found that intestine-restricted expression of the hHRG1 transgene restored total heme content, which is reduced in QKO mutants, to near-normal levels (**Figure 3c**). This transgene also normalized accumulation of the fluorescent heme analog ZnMP within intestinal lysosome-related organelles (LROs), levels of which are otherwise elevated in QKO mutants (**Figure 3d**, **Extended Data Figure 3d**). These results demonstrate that hHRG1 is sufficient to restore intestinal heme uptake and homeostasis in an intestine-autonomous manner in *C. elegans*.

Because both hHRG1 and CeHRG-1 possess tyrosine (YxxΦ, Φ = bulky hydrophobic) and acidic-dileucine ([D/E]xxxL[L/I]) motifs recognized by clathrin adaptor proteins (APs)^48^, we examined their role in HRG1 trafficking. RNAi depletion of AP-1 subunits abolished both hHRG1 and CeHRG-1 signals, while loss of AP-2 or AP-3 subunits produced milder effects (**Figure 3e**).

To further dissect mechanisms governing intestinal trafficking, we systematically depleted 45 known trafficking factors in worms co-expressing hHRG1 and CeHRG-1^53^. Twenty-one genes altered hHRG1 localization or abundance **(Supplementary Table 1)**. Knockdown of *chc-1*, a clathrin/AP-1 component required for apical sorting^54^, reduced hHRG1 expression and caused mislocalization of CeHRG-1 to the apical surface (**Figure 3f**, **Extended Data Figure 3e**). Depletion of *lin-7*, a PDZ protein regulating apico-basolateral sorting^55^, decreased hHRG1 levels on the apical membrane (**Figure 3f**). Knockdown of vacuolar H^+^-ATPase subunits (*vha-1*, *vha-4*, *vha-8*, *vha-9*) reduced hHRG1 abundance (**Figure 3f**), consistent with published HRG1-V-ATPase interactions^39^. Depletion of *vha-10* led to intracellular accumulation of both hHRG1 and CeHRG-1. Similarly, RNAi of the COPII GTPase *sar-1* decreased CeHRG-1, while depletion of COPI β-subunit *copb-1* increased CeHRG-1 but reduced hHRG1 (**Figure 3f**, **Supplementary Table 1**). Together, these findings demonstrate that hHRG1 and CeHRG-1 are trafficked through distinct effector pathways, governed primarily by their C-terminal domains.

### HRG1 localization and enrichment at the villus tip in human enterocytes

To define the subcellular localization of hHRG1 in the intestine, we performed immunofluorescence staining on human duodenal biopsy specimens. hHRG1 was detected in the anterior duodenum, a principal site of dietary iron absorption^9^, and was enriched at the villus tip in both fetal and adult tissues (**Figure 4a**, **b**). Consistent with observations in piglets^56^ and polarized MDCK-II cells, hHRG1 localized to the apical surface and sub-apical regions of enterocytes (**Figure 4b**, inset). In human intestinal organoids (HIOs) derived from human pluripotent stem cells, hHRG1 expression was restricted to differentiated enterocytes and concentrated along apical and sub-apical membranes bordering the lumen (**Figure 4c**).

**Figure 4.**
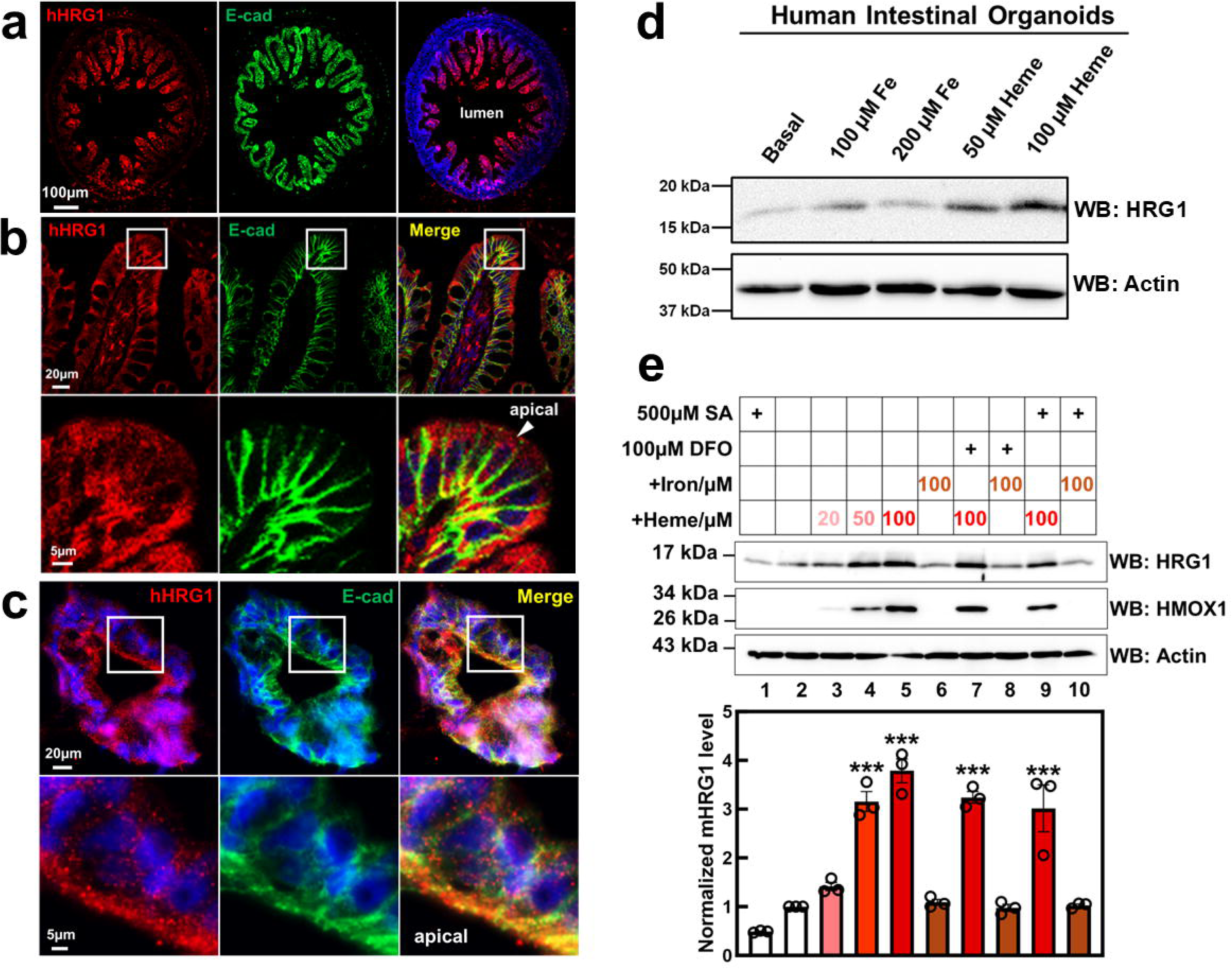
hHRG1 is enriched at the tip of the microvillus in the small intestine. **(a)** Immunofluorescence of human fetal (5X) and **(b)** human adult duodenum at (63x), and (inset) reveal that hHRG1 (red) is highly concentrated in enterocytes at the villus tip (white arrowhead) (green: E-cadherin, blue: DAPI). **(c)** Immunofluorescence of hHRG1 in fixed and frozen human intestinal organoids show apical expression of hHRG1 (red) with E-cadherin, an intestinal epithelial morphogenesis and adherent junction marker in green. **(d)** Immunoblot of human intestinal organoids grown in increasing iron and heme concentrations showed expression of hHRG1 was induced by increasing heme concentrations in the intestinal growth media. **(e)** Immunoblot of WT mouse enteroids grown in increasing iron and heme concentrations shows expression of mouse HRG1 (mHRG1) was induced by heme supplementation in the intestinal growth media. Error bars indicate SEM from three independent biological experiments. * *p* < 0.05; ** *p* < 0.01; *** *p* < 0.001.

Because HRG1 expression is independently regulated by heme and iron in bone marrow-derived macrophages^31^, we exposed HIOs and mouse intestinal enteroids to increasing concentrations of heme or iron. In both human and mouse systems, heme robustly induced HRG1 expression, whereas treating with the heme synthesis inhibitor succinylacetone (SA) or iron chelator deferoxamine (DFO) had no effect on heme-induced upregulation, indicating that HRG1 specifically responds to exogenous heme (**Figure 4d**, **e**). Together, these data demonstrate that hHRG1 localizes to the apical and sub-apical membranes of enterocytes, positioning it to mediate dietary heme uptake.

### Functional requirement of HRG1 in intestinal heme assimilation

Given the conserved subcellular localization and heme responsiveness of HRG1 in human and mouse enteroids, we leveraged mouse models to define its role in dietary heme uptake. *Hrg1*-KO mice, generated via CRISPR/Cas9-mediated editing on a C57BL/6 background, harbor a frameshift mutation in the *Hrg1* open reading frame resulting in a null allele **(Extended Data Figure 4a, b)**. These mice exhibit defective erythroid maturation and impaired macrophage-mediated heme-iron recycling, necessitating elevated dietary iron for survival^32,33^. Beyond regulation by oxygen (**Figure 1i**, **j)** and heme (**Figure 4e**), erythroid HRG1 is also responsive to erythropoietin (EPO) in vivo **(Extended Data Figure 4c)**, linking iron and heme demand to systemic erythropoietic cues ^33^. We therefore reasoned that stimulating erythropoiesis with EPO would increase systemic heme demand and, through induction of HRG1, heme absorption, providing a sensitized setting in which to test HRG1 function in vivo.

Immunoblotting of mucosal scrapings revealed region-specific HRG1 expression along the gut, with highest levels in the jejunum and colon (**Figure 5a**, **Extended Data Figure 4d, e)**. Notably, HRG1 protein was detectable in both mucosal scrapings (S) and the residual lamina propria (R) across all intestinal regions (**Figure 5a**), whereas *Hrg1* mRNA was relatively uniform in the small intestine but increased ∼5-fold in the colon (**Figure 5b**), suggesting post-transcriptional control. To resolve the dynamics of *Hrg1* expression, we generated *Hrg1^tgfp/tgfp^* knock-in mice by inserting TurboGFP into exon 3 of the *Hrg1* locus ^33^. These mice (G/G) express HRG1-tGFP fusion protein in a temporospatial manner to reflect HRG1 expression and localization. RNAscope, which enables single-molecule visualization of RNA, confirmed *Hrg1* mRNA enrichment in enterocytes, while tGFP fluorescence revealed HRG1 protein enrichment at the apical and sub-apical regions of intestinal epithelial cells (**Figure 5c**, **Extended Data Figure 4g)**.

**Figure 5.**
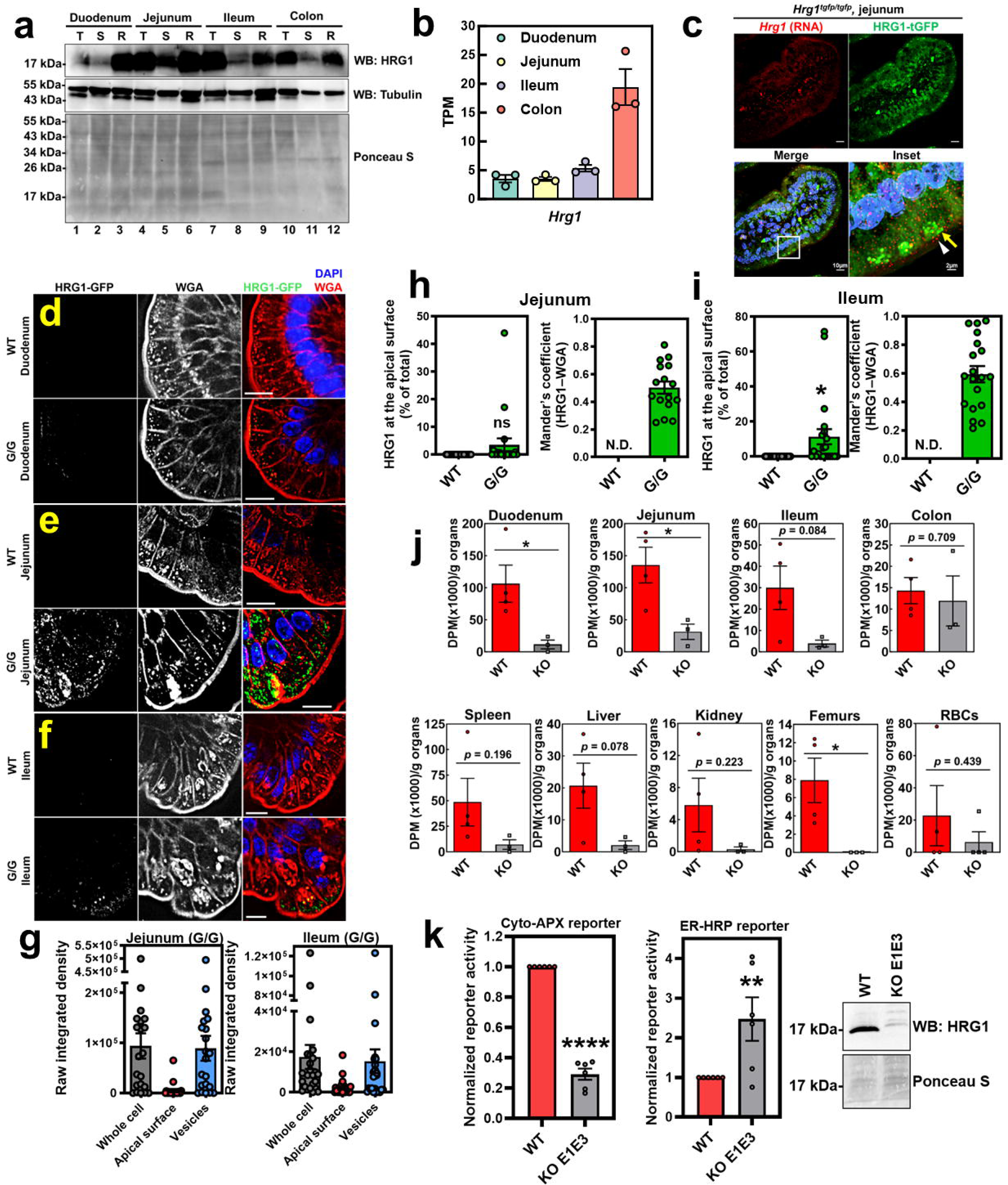
HRG1 mediates intestinal heme absorption in mice. **(a)** Immunoblots of different segments of intestine isolated from WT mice show that mHRG1 is expressed in the duodenum, jejunum, ileum and colon. T: total, S: scraping, R: remaining. **(b)** Expression of *mHrg1* RNA in different segments of intestine isolated from WT male C57BL/6 mice (8-12 weeks old). TPM: transcript per million. Graph represents the mean and SEM of three independent biological experiments. **(c)** RNAscope images of jejunum sections isolated from *Hrg1^tgfp/tgfp^* mice (G/G) show that *mHrg1* RNA was expressed in enterocytes (white arrowhead) and mHRG1 protein was enriched in vesicles (yellow arrow) underneath the brush border. Immunofluorescence analysis of the **(d)** duodenum, **(e)** jejunum, and **(f)** ileum from 8– 12-week-old WT and *Hrg1^tgfp/tgfp^* mice (G/G) reveals the apical and sub-apical localization of HRG1. Representative confocal images of intestinal tissue sections stained with an anti-GFP antibody (green) to detect HRG1-GFP and wheat germ agglutinin (WGA; red) to delineate the apical membrane. DAPI (blue) was used to visualize nuclei. Scale bars, 10 μm. **(g)** Raw integrated density showing the distribution of HRG1 at the apical surface and in intracellular vesicles in individual cells from the jejunum and ileum. Percentage of total HRG1 localized to the apical surface, calculated from the raw integrated density (HRG1-GFP) and Mander’s colocalization coefficient showing the fraction of HRG1 colocalized with WGA in **(h)** jejunum and **(i)** ileum. HRG1-GFP signal was thresholded using WT samples. Graphs represent the mean ± SEM. \**p* < 0.05 compared with WT (unpaired *t*-test). Each data point represents an individual cell. (g-i) *n* = 20–26 cells per tissue, combining three independent biological replicates. **(j)** Duodenum, jejunum, ileum, colon, spleen, liver, kidney, femurs, and red blood cells (RBCs) were collected at 24 h post ^59^Fe-labeled blood gavage. The radioactivity of each tissue was measured by Hidex AMG gamma counter and normalized by tissues weight. Graphs represent the mean ± SEM from three independent biological experiments.**(k)** Cytosolic and endoplasmic reticulum (ER) heme availability measured using compartment-targeted heme reporters. Cytosolic heme availability was measured using the cyto-APX reporter, whereas ER heme availability was measured using the ER-HRP reporter in WT and *Hrg1*-KO (E1E3) Caco-2 cells. Data represent the mean ± SEM. *n* = 6 from three independent experiments. Statistical significance was determined using an unpaired *t*-test. Western blot validation of HRG1 expression in WT and indicated *Hrg1*-KO Caco-2 cell line. Ponceau S staining was used as a loading control.

To determine whether HRG1 is present at the plasma membrane, we quantified colocalization of HRG1-GFP with wheat germ agglutinin (WGA), a fluorophore-conjugated lectin that marks the plasma membrane and cell boundaries, along the length of the small intestine (**Figure 5d-g**). The regional pattern, with lower HRG1 abundance in the duodenum relative to the jejunum and ileum in WT mice, was corroborated in *Hrg1^tgfp/tgfp^* knock-in mice, which showed stronger HRG1-GFP signal in the jejunum and ileum relative to the duodenum (**Figure 5d-f**). Of the total cellular HRG1-GFP signal, only 3 to 11% was associated with the plasma membrane at steady state (**Figure 5g**). Of this plasma membrane-associated pool, Manders’ M1 coefficient^57^, which quantifies the fraction that colocalizes with WGA, ranged from 0.5 to 0.6 in the jejunum and ileum, confirming that a substantial portion of the HRG1-GFP is genuinely membrane-associated. Together, these results indicate that at steady state, a portion of the total HRG1 pool resides at the plasma membrane, and HRG1 dynamically traffics between intracellular compartments and the apical plasma membrane in vivo (**Figure 5g-i**).

To directly assess HRG1 function in intestinal heme absorption, we performed [^59^Fe]heme tracer studies. WT donor mice on a low-iron diet were treated with phenylhydrazine to induce hemolytic anemia and stimulate erythropoiesis followed by ^59^Fe-citrate injection to label newly synthesized heme in red blood cells (RBCs) (**Extended Data Figure 4g**). After ten days, ≈90% of ^59^Fe was incorporated into heme. These [^59^Fe]heme-labeled RBCs (HI; heme-iron) or equivalent non-heme iron (NHI; ≈10% ^59^Fe-citrate plus unlabeled RBCs) were gavaged into WT and *Hrg1*-KO recipients pretreated with EPO to induce erythropoiesis and, on this basis, maximize HRG1-dependent heme uptake^33^. At 24 h post-gavage, WT mice fed HI exhibited significantly higher ^59^Fe retention in the small intestine and other organs, particularly the femurs, a major site for erythropoiesis, compared with *Hrg1*-KO mice, whereas NHI showed no such differences (**Figure 5j**, **Extended Data Figure 4h**). [^59^Fe]heme absorption was comparably high in the duodenum and jejunum, and both significantly exceeded absorption in the ileum and colon, a functional profile that does not fully mirror the region-specific pattern of *Hrg1* mRNA or protein abundance (**Figure 5a,b**), suggesting that steady-state expression level alone may not predict the fraction of HRG1 that is functionally-engaged in heme transport at a given intestinal site. Unlike iron absorption, which is largely confined to the anterior duodenum mediated by DMT1, HRG1-mediated heme absorption may occur across a broader length of the intestine, consistent with the comparable absorption observed in the duodenum and jejunum.

Because no current method allows direct quantification of heme within the endosomal or lysosomal lumen, we assessed the closest available substitutes for endolysosomal heme handling. HRG1-knockout Caco-2 cells, a human intestinal epithelial cell line cultured under non-polarized conditions, showed significantly reduced cytosolic labile heme by genetically-encoded cyto-APX reporter assays and a significant increase in signal with an ER-targeted HRP reporter (**Figure 5k**), indicating that heme normally delivered to the cytosol by HRG1 instead accumulates in the secretory pathway in its absence. This redistribution is consistent with a role for HRG1 in intracellular heme trafficking and parallels the LRO ZnMP over-accumulation phenotype in QKO worms (**Figure 3d**), where heme likewise fails to reach the cytosol and instead accumulates within intracellular compartments. Together, these loss-of-function phenotypes across two model systems indicate that HRG1 normally moves heme out of endolysosomal compartments into the cytosol. Their convergence with the intestine-autonomous rescue observed in the humanized worm model (**Figure 3**) and the heme-dependent induction of HRG1 in human and mouse enteroids (**Figure 4d**, **e**) supports a model in which this intracellular trafficking step contributes to efficient dietary heme absorption.

### Region-specific transcriptomic remodeling of the intestine by dietary heme

To define region-specific transcriptomic responses, WT and *Hrg1*-KO mice were gavaged with HI or NHI and intestinal mucosal scrapings were collected for RNAseq (**Extended Data Figure 4d**). The dataset largely comprised mucosal epithelial genes, with negligible contribution from lamina propria macrophages (**Extended Data Figure 5a, b**). Differential expression analyses revealed the most pronounced HRG1-dependent changes in the jejunum following HI administration, with lesser effects in the ileum and colon (**Figure 6a**, **b. Extended Data Figure 5c, 5d**). Of the 90 key iron/heme metabolism genes^32^, 83 were expressed in at least one intestinal segment with distinct regional patterns (**Figure 6c**, **Extended Data Figure 5c, 5e, Supplementary Table 2**). The apical iron importer *Dmt1*/*Slc11a2* was confined to duodenal mucosa and was induced by iron treatment in the WT mice^4^, whereas transferrin receptor (*Tfrc*) was primarily expressed in ileum and colon^58^ (**Figure 6c**, **Extended Data Figure 5c, 6a**). Heme feeding induced the greatest transcriptional dysregulation in the jejunum (24/83 genes), compared with duodenum (9/83), ileum (14/83), and colon (7/83) (**Figure 6c**).

**Figure 6.**
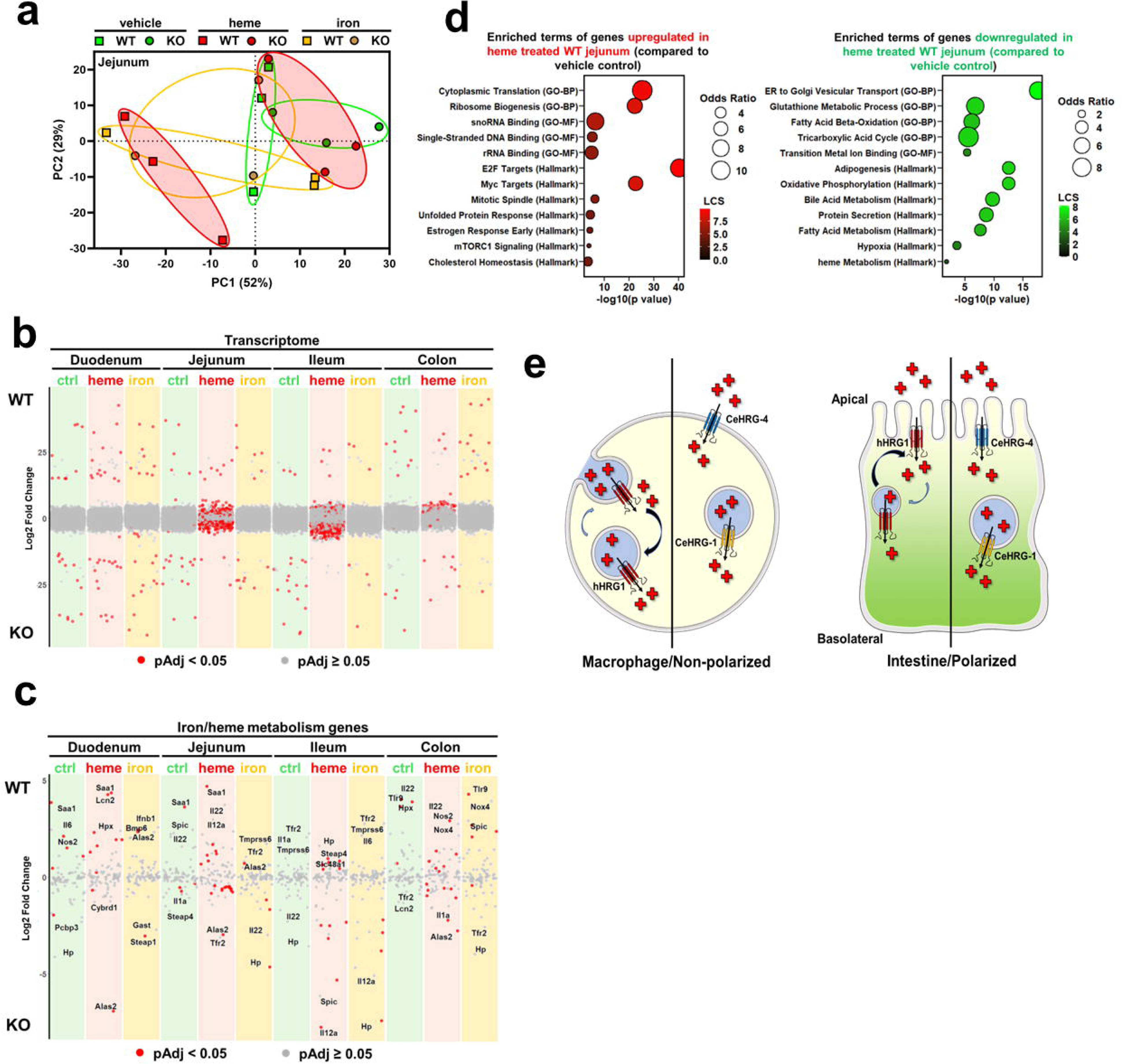
Transcriptomics of isolated enterocytes reveals differentially expressed genes (DEGs) **(a)** Principal component analysis (PCA) shows that heme exposure induced distinct transcriptome responses between WT and KO jejunum. Red shade: RNA samples extracted from the WT and *Hrg1*-KO jejunum exposed to heme treatment. **(b)** Multiple comparison plot of differentially expressed genes (DEGs) of the transcriptome between WT and KO mice. **(c)** Multiple comparison plot of differentially expressed iron-heme metabolism genes between WT and KO mice. Genes that have positive Log2 Fold Change values were upregulated in WT and vice versa. Ctrl: vehicle control, Heme: heme treatment, Iron: iron treatment. pAdj: adjusted *p* value. **(d)** Gene set enrichment analysis of pathways enriched in heme treated WT jejunum. DEGs (p < 0.05) were analyzed by Enrichr^84^ and results of three libraries (GO-BP: GO Biological Process 2025, GO-MF: GO Molecular Function 2025, Hallmark: MSigDB Hallmark 2020) were plotted in RStudio by ggplot2. LCS: log2 transformed Combined Score. **(e)** Working model of hHRG1 trafficking and function in non-polarized and polarized cells. Error bars indicate SEM from three independent biological experiments. * *p* < 0.05; ** *p* < 0.01; *** *p* < 0.001.

Gene set enrichment analyses revealed that heme treatment in the WT jejunum disrupted translation, glutathione metabolism, the TCA cycle, and heme metabolism (**Figure 6d**).Moreover, ER-to-Golgi vesicular trafficking pathways were also significantly perturbed. While iron treatment elicited overlapping yet distinct responses in the jejunum, heme and iron triggered entirely divergent transcriptional programs in the ileum **(Extended Data Figure 6b-d).** Overall, these findings show that dietary heme induces region-specific transcriptional responses in the intestine that are distinct from those triggered by iron, with pronounced HRG1-dependent gene expression changes particularly evident in the jejunal epithelium.

## DISCUSSION

The mechanism by which heme enters intestinal epithelial cells, whether through endocytosis, direct transport, or both, had long been unclear. Early histochemical studies in dogs and rats detected intact heme at the microvillar surface and within apical endosomes,^16–18^ consistent with endocytic uptake. Complementary cell-based assays using the fluorescent heme analog zinc mesoporphyrin demonstrated heme-specific, heme-regulated uptake in intestinal cells^59^. Stable isotope tracing in humans and rats further revealed distinct patterns of tissue utilization between HI and NHI^60,61^, but the transporter responsible for moving heme across the enterocyte membrane remained unidentified.

Here, we present multiple lines of evidence identifying hHRG1 as a key mediator of luminal heme absorption by transporting dietary heme from the intestinal lumen into the cytoplasm (**Figure 6e**). First, functional assays in yeast, worms, and mammalian cells establish HRG1 as a high-affinity heme importer. Second, HRG1 expression is enriched in the small intestine, where most heme and iron absorption occurs, and localizes to the villus tip of enterocytes. Third, its distribution across apical and subapical domains in intestinal organoids and polarized cells, together with evidence of vesicular recycling via the plasma membrane, aligns with predicted endocytic retrieval motifs in the C-terminus. Fourth, HRG1 expression is regulated in a heme-dependent manner in human intestinal organoids (HIOs), mouse enteroids, and intestine, paralleling known iron and heme-responsive genes such as FPN1 and HMOX1^31,62–65^. And finally, *Hrg1*-deficient mice exhibit reduced dietary heme-iron absorption. We propose that the C-terminal recycling motifs facilitate HRG1 endocytic retrieval from the membrane in a heme- or iron-dependent fashion, modulating surface abundance to maintain heme uptake analogous to copper, iron, and zinc transporters^66–68^. This model is physiologically consistent with the shared mechanisms of heme-iron uptake in enterocytes from hemoglobin, myoglobin and hemoproteins and heme-iron recycling in macrophages from senescent RBCs^69^.

At steady state, HRG1 resides predominantly on endolysosomal membranes, where it colocalizes with LAMP1 in mammalian cells. This does not, however, preclude HRG1 from cycling through the plasma membrane, as our in vivo WGA colocalization data indicate. Such low steady-state surface residence is not unusual for actively-recycling transporters. Only ≈20% of the total cellular pool of transferrin receptor (TfR/CD71), typically used to mark the plasma membrane, is present on the cell surface at steady state ^70^. Like HRG1, TfR possesses a cytoplasmic YXXΦ (YTRF) internalization motif ^71^. We therefore favor a model in which HRG1 cycles between the apical plasma membrane and endolysosomal vesicles, engaging heme transport at both locations rather than exclusively at one, consistent with the concept of a transceptor, a membrane protein with both solute-transport and receptor-like activity ^72^.

The jejunal predominance of HRG1 protein abundance and HI-responsive gene expression reported here contrasts with the classical view that dietary heme-iron absorption is duodenum-predominant. That model derives largely from guinea pig, pig, and rat studies. In guinea pigs, injected hemoglobin yields far higher heme recovery in the duodenum than in the jejunum, ileum, or colon ^22^, but this pattern is not conserved across mammals, as in vitro heme-splitting activity in dogs is comparable across duodenum, jejunum, and ileum ^73^. To our knowledge, no prior study has characterized region-specific heme-iron absorption or heme-responsive gene expression along the mouse intestine. The data presented here are the first to do so and are internally consistent once interpreted on their own terms. HRG1 protein abundance and HI-responsive gene expression both peak in the jejunum in mice. Mice also differ from guinea pigs and humans in their reliance on dietary heme as an iron source ^22^, which may help explain why mice have not evolved the same degree of duodenal specialization for heme handling seen in more heme-dependent species ^74^. We propose this species-specific variationas a plausible explanation for the regional pattern observed here.

A limitation of our mouse studies is the use of germline *Hrg1*-knockout mice, which cannot on their own distinguish a direct, cell-autonomous role for HRG1 in the intestine from an indirect effect of disrupted systemic heme homeostasis in other tissues, analogous to the liver-hepcidin axis regulating systemic iron homeostasis through fine-tuning intestinal iron uptake ^75^. The intestine-autonomous rescue of heme content and ZnMP handling by human HRG1 expression in the humanized *C. elegans* model provides the strongest currently attainable evidence that HRG1 acts directly within the intestinal epithelium, independent of its role elsewhere.

Consistent with its role as an apical heme importer, mammalian HRG1 predominantly localizes to the apical membrane despite harboring evolutionarily conserved, non-canonical basolateral-like sorting motifs (YRADF and DISIL) across vertebrates (**Extended Data Figure 7**). Basolateral targeting is typically driven by well-defined motifs such as YxxΦ and [D/E]xxxL[L/I] that interact with clathrin adaptor complexes, whereas apical sorting determinants are more variable, often residing in extracellular loops, transmembrane domains, or cytosolic regions^76–78^. We speculate that HRG1’s imperfect motifs enable it to evade strict basolateral sorting, allowing apical localization while retaining the capacity for retrograde trafficking in non-polarized cells^76, 79–81^ (**Figure 6e**). In contrast, CeHRG-1, but not CeHRG-4, contains canonical tyrosine- and dileucine-based motifs directing it to endo-lysosomal vesicles in both polarized and non-polarized cells. These differences in sorting signals likely reflect evolutionary adaptations: as a free-living heme auxotroph, *C. elegans* evolved multiple HRG1 paralogs with specialized intracellular roles to optimize heme utilization while minimizing toxicity, whereas vertebrates consolidated this function into a single, versatile HRG1 transporter capable of dynamic localization depending on tissue context. How heme subsequently exits the enterocyte across the basolateral membrane, however, remains unresolved. Given its amphipathic, metallolipid nature, dietary heme may cross the basolateral membrane via transcytosis, dedicated basolateral transporters, or lipid-related export pathways, potentially mirroring cholesterol efflux in chylomicrons via the lymphatic system^82,83^.

## SUPPLEMENTARY INFORMATION INDEX

Extended Data Figures 1-7

Supplementary Table 1, Table 2, Video 1

## ACKNOWLEDGMENTS

We thank Drs. Juan Bonifacino, Rafael Mattera, Andy Golden, David Bodine, Caroline C. Philpott, Jennifer Lippincott-Schwartz, Vladislav Verkhusha and François Canone-Hergaux for reagents. This work was funded by the National Institutes of Health (DK125740, DK134583, DK074797, and DK137863). We thank Shilpa Dilip Kumar and the Confocal Microscopy Core at the Center for Innovative Biomedical Resources, University of Maryland School of Medicine Baltimore, and the use of the Zeiss LSM980 Airyscan 2 (supported by NIH 1S10OD025223) at the Imaging Core Facility at the University of Maryland College Park. We thank the Flow Cytometry Core, which is supported by the Maryland Department of Health: CH-649-CRF and the National Cancer Institute: P30CA134274. The [^55^Fe] and [^59^Fe] isotope used in this research was supplied by the U.S. Department of Energy Isotope Program, managed by the Office of Isotope R&D and Production.

## AUTHOR CONTRIBUTIONS

I.H., X.Y. and A.B. conceived the study, designed experiments, interpreted data, and wrote the manuscript. X.Y., A.B., I.B., S.G., X.Z., C.H., T.K.S., R.P., S.D., T.K., I.H.M. performed the yeast, worm, human cell lines, and mouse experiments. X.X., N.D., H.T., J.R.S., Y.M.S. were involved in culturing and immunohistochemistry of HIOs and enteroids and handling human biopsy samples. S.O. performed the RNAscope and immunohistochemistry of mouse intestines. I.H.M., S.O., J.F.C., J.S. and Y.S. participated in the study design or analyzed the data. X.Y., I.B. and I.H. wrote the revised paper with input from all authors. All authors read and approved the manuscript.

## DECLARATION OF INTERESTS

I.H. is the President and Founder of Rakta Therapeutics Inc., a company involved in the development of heme transporter-related diagnostics.

## DATA AVAILABILITY

All data generated or analyzed during this study are included in the published article, Supplementary Information, and Source Data files. The raw RNA-sequencing data generated in this study have been deposited in the NCBI Sequence Read Archive (SRA) under BioProject accession PRJNA1492678. Source data underlying the graphs and immunoblots are provided with this manuscript. Additional information required to reanalyze the data reported in this paper is available from the corresponding author upon reasonable request.

## ANIMAL ETHICS DECLARATION

All animal procedures were conducted in accordance with the guidelines of the Institutional Animal Care and Use Committee (IACUC) at the University of Maryland, Baltimore (Protocol #1022007).

---

**Extended Data Figure 1. Biochemical characterization of hHRG1. (a)** Topology of CeHRG-1, CeHRG-4 and hHRG1 predicted by DeepTMHMM. Tyrosine- and di-leucine-based sorting motifs are shaded in red and blue, respectively. **(b)** FPP assay indicated both the N- and C-termini of HRG1 proteins are cytoplasmic. Scale bars, 10 μm. **(c)** hHRG1 migrated as multiple bands on BN-PAGE gel, indicating it may form higher-order oligomers. Increasing concentrations (0.5% to 2%) of digitonin were used to solubilize membrane proteins. **(d)** Immunoblot of hHRG1-HA in transiently transfected HEK293 cells under normoxia (20% O_2_) and hypoxia (1% O_2_) conditions. **(e)** Yeast growth assay of *hem1*Δ strain transformed with HRG1 constructs under different pH conditions. The pH of growth plates was adjusted with HCl or NaOH prior to autoclaving. **(f)** Pellet of HEK293 cells transfected with empty vector or hHRG1 grown with HD + SA + 20µM heme, protoporphyrin IX (PPIX) or hematoporphyrin (HP). Images of cell pellets from PPIX and HP incubation were taken with UV excitation. **(g)** and **(h)** Substrate specificity of hHRG1 was determined in HEK293 cells. Competing cytosolic **(g)** and ER **(h)** heme uptake by adding vitamin B_12_ in transfected HEK293 cells supplemented with HD + SA + 1µM heme. Error bars indicate SEM from three independent biological experiments. * *p* < 0.05; ** *p* < 0.01; *** *p* < 0.001.

**Extended Data Figure 2. C-terminal modules determine HRG1 proteins subcellular localization. (a)** Tracks of hHRG1-EGFP labeled vesicle movement over a two-minute period were drawn by the ImageJ TrackMate function. Multiple hHRG1-EGFP labeled vesicles trafficked to or move along the plasma membrane during the recording time. **(b)** Cartoon illustration of HRG1 protein chimeras. **(c)** Immunoblotting analysis of HRG1 protein chimeras expressed in HEK293 cells. Banding pattern **(d)** Subcellular localization of HRG1 protein chimeras expressed in HEK293 cells. **(e)** Hutu80 and HepG2 cells were transfected with hHRG1-EGFP and LAMP1-mCherry and treated with 50µM CQ. Treated cells showed enlarged vesicles and increased hHRG1-EGFP localization on the plasma membrane. **(f)** Immunoblotting analysis of HRG1 protein chimeras expressed in *hem1*Δ yeast cells. **(g)** β-galactosidase assay of HRG1 protein chimeras expressed in the *hem1*Δ yeast strain. Scale bar: 10 μm for all images unless otherwise specified. Error bars indicate SEM from three independent biological experiments. * *p* < 0.05; ** *p* < 0.01; *** *p* < 0.001.

**Extended Data Figure 3. Study the trafficking and function of hHRG1 in humanized worm models. (a)** Illustration for generating QKO mutant worm strain (IQ6926) with CRISPR/Cas9. The triple knockout mutant (IQ6925) strain was generated by removing *hrg-5&hrg-4&hrg-6* in a 5 Kb region by CRISPR/Cas9 technique, then crossed to the *hrg-1(tm3199)* strain to generate the QKO strain. **(b)** Immunoblotting analysis of ectopically expressed HRG1 proteins in HEK293 cells (left) and worms (right). **(c)** Expression of hHRG1 in worms lacking all four HRG-1 homologs fully rescued embryonic lethality caused by deficiency in heme uptake (data collected over the entire adulthood: day 1 to day 5). Shaded strains are all in QKO background. Graph represents the mean and SEM of three independent biological experiments. **(d)** Fluorescence and DIC images of ZnMP (red) pulsed WT, QKO, and QKO; hHRG1 worms quantified in Fig 3d. **(e)** RNAi depletion of trafficking and endocytic proteins in *C. elegans* expressing CeHRG-1-GFP (green) resulted in altered CeHRG-1 expression and localization. Red: Fluorescent heme analog Zn(II) mesoporphyrin IX (ZnMP). Scale bars, 10 μm. Error bars indicate SEM from three independent biological experiments. * *p* < 0.05; ** *p* < 0.01; *** *p* < 0.001.

**Extended Data Figure 4. Mice show differential absorption of heme iron vs. nonheme iron. (a)** Schematics of the genetic lesion in the *Hrg1*-KO mice (M10). **(b)** Immunoblot of the spleen and liver from WT and *Hrg1*-KO mice in control or EPO-injected conditions. **(c)** Percentage of HRG1-positive cells in each erythroblast population from the bone marrow (BM) and the spleen (SP) of *Hrg1^tGFP/+^* male control (n=2) and EPO-injected mice (n=4). **(d)** Workflow of intestinal sample collection for RNA sequencing (RNAseq) and immunoblotting. **(e)** Immunoblots of enterocytes collected by scraping from different segments of intestine isolated from WT and KO mice show that mHRG1 was expressed in duodenum, jejunum, ileum and colon. Mice were injected with 200 U EPO and gavaged with 100 µL of red blood cells (noted as heme) **(f)** RNAscope images of jejunum sections isolated from *Hrg1*^-/-^ (KO) mice show that mHRG1 protein absent in the KO mice. **(g)** Workflow of [^59^Fe] heme absorption assay in mice. **(h)** Duodenum, jejunum, ileum, colon, spleen, liver, kidney, femurs, and red blood cells (RBCs) were collected at 24 h post ^59^Fe gavage. The radioactivity of each tissue was measured by Hidex AMG gamma counter and normalized by tissues weight. Error bars indicate SEM from three independent biological experiments. * *p* < 0.05; ** *p* < 0.01; *** *p* < 0.001.

**Extended Data Figure 5. WT and *Hrg1*-KO mouse intestine segments show distinct transcriptome responses to heme and iron treatment. (a)** Principal component analysis (PCA) shows that RNA samples isolated from different intestinal segments were clustered based on tissue type. **(b)** Gene expression heat map of enterocyte and macrophage marker genes indicates the RNA samples collected for RNAseq analysis were from enterocytes. **(c)** Gene expression heat map of 83 heme and iron metabolism genes. **(d)** Multiple comparison plot of differentially expressed genes (DEGs) of the transcriptome between treatment (heme or iron) and vehicle control conditions. Genes that have positive Log2 Fold Change values were upregulated with heme or iron treatment and vice versa. **(e)** Multiple comparison plot of differentially expressed iron-heme metabolism genes between treatment (heme or iron) and vehicle control conditions.

**Extended Data Figure 6. RNAseq analysis of heme and iron exposed mouse intestine segments. (a)** Expression levels of iron-heme metabolism genes in heme and iron exposed mouse intestine segments. TPM: transcript per million.**(b)** Gene set enrichment analysis of pathways enriched in iron treated WT jejunum. **(c)** Gene set enrichment analysis of pathways enriched in heme treated WT ileum. **(d)** Gene set enrichment analysis of pathways enriched in iron treated WT ileum. Data collected from three independent biological experiments. DEGs (*p* < 0.05) were analyzed by Enrichr and results of three libraries (GO-BP: GO Biological Process 2025, GO-MF: GO Molecular Function 2025, Hallmark: MSigDB Hallmark 2020) were plotted in RStudio by ggplot2. LCS: log2 transformed Combined Score.

**Extended Data Figure 7. Alignment of HRG1 homologs. (a)** Sequence alignment of vertebrate HRG1 homologs. **(b)** Sequence alignment of nematode HRG1 homologs. Tyrosine- and di-leucine-based sorting motifs are shaded in red and blue, respectively. *B. malayi*: *Brugia malayi*, *A. ceylanicum*: *Ancylostoma ceylanicum*, *G. rostochiensis*: *Globodera rostochiensis*, *M. incognita*: *Meloidogyne incognita*.

**Supplementary Table 1.** RNAi depletion of trafficking factors in *C. elegans* alters hHRG1 and CeHRG-1 abundance and trafficking.

**Supplementary Table 2.** Gene expression of heme and iron metabolism genes.

**Supplementary Video 1.** Trafficking of hHRG1-EGFP and LAMP1-mCherry in a live HEK293 cell.

## METHODS

### Key resources table

The KRT file is included separately.

### Resource availability Lead contact

Requests for further information and resources should be directed to and will be fulfilled by the lead contact, Iqbal Hamza.

### Materials availability

Reagents used in this study are listed in the key resources table. Reagents generated in our laboratory in this study or previous studies are available upon request.

### Data and code availability

Data generated in this study were aligned using the mouse reference genome mm39 and will be deposit to the Gene Expression Omnibus. Data generated in this study were aligned using the mouse reference genome mm39. All raw sequencing data generated in this study have been deposited in the NCBI Sequence Read Archive (SRA) under the BioProject accession PRJNA1492678. Any additional information required to reanalyze the data reported in this paper

### Experimental model details

#### Cell lines

HEK293 (ATCC, CRL-1573), Hutu-80 (ATCC, HTB-40), HepG2 (ATCC, HB-8065) and MDCK-II (ATCC, CRL-2936) cells were cultured in Dulbecco’s modified Eagle’s medium (DMEM; GIBCO) containing 10% fetal bovine serum (FBS; GIBCO), 1% penicillin-streptomycin (GIBCO) at 37°C, 5% CO_2_. For ectopic expression, cells were seeded at 40% confluency at 24 h prior to transfection. Growth media was replaced 30 minutes prior to transfection, the transfection complex composed of 1 µg plasmid DNA and 3 µL PolyJet (SignaGen) was prepared and added to every one million cells. The growth media of transfected cells was replaced after 24 h, and cells were harvested at 40 h post transfection.

#### C. elegans

Worm strains were maintained on Nematode Growth Medium (NGM) agar plates supplemented with OP50 bacteria at 20 °C. The quadruple knockout strain (QKO, IQ6926) that lacks all of the four HRG-1 homologs was generated by deleting *hrg-5*, *hrg-4* and *hrg-6* with CRISPR/Cas9 system as described elsewhere^85^, and crossing to strain IQ6908 *[hrg-1(tm3199)]*^34^. All of the expression plasmids for transgenic worm strains were constructed using the multisite Gateway system (Invitrogen). Transgenic worm strains were generated by microparticle bombardment. 10 µg of the expression constructs was mixed with 5 µg of *unc-119* rescue plasmid pDP#MM016B and co-bombarded into *unc-119(ed3)* worms using the PDS-1000 particle delivery system (Bio-Rad). At least two transgenic lines of each construct were isolated and analyzed for all the experiments.

RNAi knock down was performed as previously described. Briefly, the worms were bleached to synchronize the population, hatched overnight in M9 buffer, then allowed to develop to the L3 larval stage on HT115(DE3) bacteria seeded NGM plates. L3 worms were placed on plates containing dsRNA producing bacteria, and developed for two additional days. The localization of HRG1 proteins was examined by immobilizing worms with 5 mM levamisole and imaging with confocal microscopy. hHRG1-EGFP and CeHRG-1-mCherry in worms exposed to dsRNA depletion were scored for differences in signal abundance and localization in comparison to worms exposed to the feeding vector. Zn(II) mesoporphyrin IX (ZnMP) staining was conducted by culturing L4 worms from RNAi plates with 50 µM ZnMP overnight, washing with M9 buffer and imaging with a Zeiss LSM 710 confocal microscope using argon and neon lasers and a 63x oil immersion lens. Images were captured with the following excitation (Ex) and emission wavelength (Em) settings: DAPI (Ex: 405 nm, Em: 453 nm), EGFP (Ex: 488 nm, Em: 516 nm), mCherry (Ex: 561 nm, Em: 596 nm), ZnMP (Ex: 405 nm, Em: 596 nm).

#### S. cerevisiae

All yeast strains were maintained on YPD agar plates with corresponding additional nutrient supplies: strain *hem1*Δ(6D): add 250 µM aminolevulinic acid (ALA), strains AH109 and HF7c: add 30 µg/ml adenine hemisulfate. For ectopic expression, yeast cells were transformed using the lithium acetate method^86^. Spot growth assays and β-galactosidase reporter assays were performed as previously described^34^.

### Mouse intestinal organoids

L-WRN conditioned media were generated as described elsewhere^87^. Briefly, L-WRN cells (ATCC) were recovered in media with dual selection [Advanced DMEM/F12 (Gibco) + 20% FBS (GeminiBio; ≤10EU/mL) + 1% GlutaMAX (Gibco) + 1% Pen/Strep (Gibco) + Geneticin/G418 & Hygromycin (both 0.5 mg / mL)] and grew to 80-90% confluency (∼five days) without media change. Cells were then split into 10 new plates without antibiotic selection. Once cells reached 80% confluent (∼two days), the media was collected and replaced on each plate every day for 10 consecutive days. L-WRN conditioned media were evaluated by testing proliferation of mouse intestinal organoids derived from WT mice.

Mouse enteroids were derived from WT mice by harvesting the full intestines from mice using a standard dissection protocol, followed by fileting the open jejunum. Fileted jejunum was dissociated with 10 mM EDTA, pH 8.0 in cold PBS for 10 minutes at 4°C and gently scraped to remove epithelial cells. Crypts were collected by incubating the remaining tissues for an additional 45 minutes at 4°C with 15 mM EDTA, pH 8.0 in cold PBS, decanting entire solution through a 70 µm filter and centrifuging the solution at 500g for 5 minutes at 4°C. Crypts were then resuspended in Matrigel (Corning) and cultured in HCM media (Advanced DMEM/F12, 50% L-WRN conditional media, 2mM GlutaMax, 10mM HEPES, 1x N-2 supplement, 1x B-27 supplement -Vitamin A, 1mM N-Acetyl-L-cysteine, 100 ng/mL huEGF, 100 ng/mL Primocin, 500 nM A 83-01, 10 µM SB 202190, 10 µM Y-27632 and 2.5 µM CHIR99021).

### Animal model

All mice were maintained under a 12-h light/dark cycle in the animal facilities at the University of Maryland School of Medicine. Animals had *ad libitum* access to tap water and a standard laboratory chow diet. *Hrg1^-/-^* (*Hrg1*-KO) mice (mutant M10) were generated in the C57BL/6 strain using CRISPR/Cas9 targeting exon1 as previously described ^32^. The M10 mutants have a 2 bp insertion, 1 bp deletion resulting in a frameshift after the 37^th^ amino acid within the *Hrg1* ORF. Genotypic segregation was assessed in 21-day-old (P21) pups. *Hrg1*-KO mice were genotyped using tail genomic DNA with a custom TaqMan SNP Genotyping Assay (Thermo Fisher Scientific) run on a Bio-Rad CFX Duet system. Wild-type (WT) mice refer specifically to WT littermates of the *Hrg1*-KO strain. All animal procedures were conducted in accordance with the guidelines of the Institutional Animal Care and Use Committee (IACUC) at the University of Maryland, Baltimore (Protocol #1022007).

To generate *TurboGFP* (tGFP, *tgfp*) knock-in mice for tracking HRG1 expression and localization, the guide RNA (5′-CCTTAGTGATTTCTAACCCAGGG-3′) targeting the *Hrg1* locus was purchased from Sage Laboratories (St. Louis, MO). Cas9 RNA was obtained from TriLink Biotechnologies (San Diego, CA). The repair template was generated by synthesizing the *TurboGFP* sequence flanked by 250 bp homology arms upstream and downstream of the *Hrg1* stop codon and cloned into the pUC57 vector (GenScript). The plasmid was purified using a 2× CsCl gradient (Lofstrand Labs, Ltd.) and linearized with *NheI* and *XbaI* restriction enzymes. The guide RNA and Cas9 RNA were mixed at a final concentration of 5 ng/µL each in 10 mM Tris, 0.25 mM EDTA, pH 7.5 for microinjection. Pronuclear injection was performed using standard procedures^88^. Fertilized eggs were collected from superovulated C57BL/6J females approximately 9 h after mating with C57BL/6J males. Pronuclei were injected using glass capillary needles with a 1–2 µm opening, pulled with a Sutter P-1000 micropipette puller. Injections were performed with a FemtoJet 4i microinjector (Eppendorf) in continuous-flow mode, delivering approximately 2 pL of RNA solution per embryo. Injected embryos were surgically transferred into the oviducts of pseudo-pregnant CB6F1 (BALB/cJ × C57BL/6J) recipient females. Genomic DNA was isolated from tail biopsies of founder (F_0_) mice. The *TurboGFP* insertion was amplified by PCR using the following primers: Forward: 5′-CCATCACAGTGTCTTTCTGAAGGG-3′; Reverse: 5′-AGACCACACTCGTCCTGCTG-3′.

PCR products were sequenced to confirm the correct *TurboGFP* integration. F_0_ founders carrying the targeted insertion were crossed with C57BL/6J mice to generate heterozygous F_1_ offspring. Heterozygous F1 mice were then intercrossed (F) to obtain homozygous knock-in animals or backcrossed (N) to C57BL/6J mice for colony propagation. *Hrg1^tgfp/tgfp^* mice were genotyped at P21 using PCR with the following primers: Forward: 5′-TACTTAGCCTCTACGCCC-3′; Reverse 1: 5′-TGCTCTTCATCTTGTTGGTCATGCGGC-3′; Reverse 2: 5′-TAACGGGCAGATTGGGCAGATTGGC-3′.

### Method details

#### Plasmid construction and protein chimeras

To make expression plasmids for mammalian cells, the open reading frame (ORF) of CeHRG-4, CeHRG-1 and hHRG1 and their C-terminal hemagglutinin (HA) epitope-tagged versions were subcloned into pEGFP-N1 and pcDNA3.1/Zeo(+) vectors using XhoI + BamHI sites and BamHI + XhoI sites, respectively. The chimeric constructs were designed by predicting the N-termini, transmembrane domains (TMDs) and the C-termini of HRG1s using DeepTMHMM, and cloned by fusion PCR with overlap sequences from the corresponding constructs. For worm and yeast constructs, the coding sequence of hHRG1 was synthesized (Twist Bioscience) for optimal expression.

#### Heme and porphyrins solution preparation

To prepare a 10 mM hemin chloride solution for worm and yeast culture, 130 mg of hemin chloride (Frontier) was dissolved in 15 mL of 0.3 M NH_4_OH. The pH of the solution was then adjusted to 8.0 (+/-0.05) with concentrated HCl. Finally, the solution was brought to a final volume of 20 mL with the addition of 0.3 M NH_4_OH, pH 8.0. For mammalian cell and intestinal organoid culture, heme solution was prepared in the form of heme:arginate (1:4) by dissolving 25 mg hemin chloride and 26.7mg L-Arginine in a mixture of 100μL ethanol, 400μL propylene glycol and 500μL Milli-Q water. The heme solution was then sterilized by passage through a 0.22 µm filter. Protoporphyrin IX (PPIX), Zn(II) mesoporphyrin IX (ZnMP) and Ga(III) protoporphyrin IX (GaPPIX) were prepared similarly as 1 mM stocks in 0.3 M NH4OH.

#### PNGaseF treatment of HEK293 cells

HEK293 cells were transfected with the following plasmids: (1) pcDNA3.1/Zeo(+)-hHRG1-HA (2) pcDNA3.1/Zeo(+)-hHRG1-T66-NG42-HA or (3) pcDNA3.1/Zeo(+)-hHRG1-S102-NG42-HA. Two days post transfection, the cells were collected and lysed with a buffer (20 mM HEPES, pH 7.4, 150 mM NaCl, 0.5% Triton X-100) containing protease inhibitors (Roche). Cellular extracts were treated with peptide N-glycosidase F (PNGaseF, New England Biolabs) at 37°C for 1 h (500 units per 100 µg protein) before being subjected to SDS-PAGE and the expressed proteins were detected using anti-HA antibody (Sigma-Aldrich).

#### Fluorescence protease protection (FPP) assay

The FPP Assay was carried out as previously reported^89^. HEK293 cells were grown in LabTeK cover glass culture chambers (Nunc) and transfected with hHRG1-EGFP, EGFP-hHRG1, CeHRG-1-EGFP, and CeHRG-4-EGFP constructs. Cultures were incubated for 24 h and then the cells were washed three times with KHM buffer (20 mM HEPES, pH 6.5, 110 mM potassium acetate, and 2 mM MgCl_2_). Micrographs of selected cells were recorded using a DMIRE2 epifluorescence microscope (Leica) connected to a Retiga 1300 cooled Mono 12-bit camera. Time-lapse images were acquired before and after proteinase K digestion (50 ug/ml, 3 minutes each). Following this, the cells were treated with both 30 mM digitonin (Sigma-Aldrich) and proteinase K and images were recorded 1, 2 and 3 minutes after treatment.

#### Blue native–PAGE (BN-PAGE)

BN-PAGE was conducted as described elsewhere^90^. Briefly, HEK293 cells transfected with hHRG1-HA construct were harvested and lysed in a buffer (50 mM NaCl, 5 mM 6-aminocaproic acid, 50 mM imidazole, 1mM EDTA, pH 7.0, 1% digitonin) containing protease inhibitors. The lysates were loaded to a 5% to 13% gradient gel with high molecular weight markers (HMW, GE Healthcare). Proteins were separated for one h at 70V, 4°C, then overnight at 120V until the dye almost ran off the gel. The gel was transferred to a pre-equilibrated PVDF membrane at 500mA for 2.5 h on ice and stained with anti-HA antibody (Sigma-Aldrich). For 2-D BN/SDS-PAGE, the gel slice was cut from BN-PAGE and separated by 12% SDS-PAGE.

#### [^55^Fe] heme uptake in yeast cells

^55^Fe heme was non-enzymatically synthesized by incorporating 18 mCi/mg ^55^FeCl_3_ (Perkin Elmer) into protoporphyrin IX (Frontier Scientific) as previously outlined. [^55^Fe] heme uptake was monitored in W303 *S. cerevisiae* transformed with the pYES-DEST52-hHRG1-HA construct. Following transformation, ^55^Fe heme uptake was assayed as referenced^91^ with the following modifications to the protocol. Briefly, the ^55^Fe heme uptake buffer contained 5.6 mM MES pH 5.5, 50 mM sodium citrate, 5 % glucose and 0.05 % tween 80, while the quench buffer contained 200 μM hemin chloride and no glucose. Following ^55^Fe heme uptake and quenching, the samples were washed four times in wash buffer containing 5.6 mM MES pH 5.5, 50 mM sodium citrate, and 0.05 % Tween-80. For dose response [^55^Fe] heme assays, transformed yeast samples were incubated with [^55^Fe] heme from 0 μM to 50 μM and quenched after 30 minutes at 30°C or at 4°C. Retained [^55^Fe] heme was determined by scintillation counting. [^55^Fe] heme uptake was determined by subtracting the DPM values for samples at 4°C from the samples at 30°C.

#### Peroxidase reporter activity assay

Peroxidase reporter activity was assayed as previously described^43^. Heme depletion (HD) FBS was prepared by incubating 500mL FBS (GeminiBio) with 10 mM ascorbic acid at 37°C, 50 rpm for seven h, dialyzed three times with 3L cold sterile PBS using dialysis tubing (Spectrum). Prior to transfection, basal growth medium was replaced by HD + SA (0.5 mM succinylacetone) medium, and replaced again with the same medium 24 h after transfection with heme (and/or vitamin B_12_) supplementation, inoculated for an additional 16 h before harvesting. Cells were lysed in a buffer containing 20 mM HEPES, pH 7.4, 150 mM NaCl, 0.5% Triton X-100 and protease inhibitors. Peroxidase reporter activity was determined by mixing 0.1 μL (ER-HRP) or 10 μL (cyto-APX) cell lysate with 190μL freshly prepared peroxidase assay buffer (0.1 mg/mL o-dianisidine, 0.02% H_2_O_2_ in 0.1M NaH_2_PO_4_/Na_2_HPO_4_ buffer, pH 6) in a 96-well plate, and immediately measured absorbance at 440nm (A440) and 600nm (A600) for 30 minutes using a plate reader (BioTek).

#### Live Cell Imaging

HEK293 cells were co-transfected with hHRG1-EGFP and LAMP1-mCherry constructs then imaged using Nikon W1 spinning disk confocal microscope. During imaging, the temperature was maintained at 37°C with 5% CO_2_ supply. Image stacks were collected every 1.1 seconds over 3 minutes. Data processing included denoising and deconvolution using the Nikon NIS-Elements software. Tracks of hHRG1-EGFP labeled vesicles were drawn by the ImageJ TrackMate function. Images were captured with the following settings: EGFP (Ex: 488 nm, Em: 525 nm), mCherry (Ex: 561 nm, Em: 596 nm).

#### Cell polarization

MDCK2 cells were plated on Corning transwell filters and allowed to form a monolayer. The formation of tight junctions was confirmed by trans-epithelial resistance readings (TEER) in the range of 400-500 ohms. Before the cells had formed tight junctions, they were with co-transfected with marker (NTCP-EGFP, EGFP-Syntaxin-3, LAMP1-EYFP) and HRG1 constructs as described above. Images were captured using a Zeiss LSM 710 confocal microscope and a 63x oil immersion lens with the following settings: DAPI (Ex: 405 nm, Em: 453 nm), ECFP (Ex: 458nm, Em: 485 nm), EGFP (Ex: 488 nm, Em: 516 nm), EYFP (Ex: 488 nm, Em: 565 nm), WGA Alexa Fluor 633 (Ex: 633 nm, Em: 670 nm).

#### Immunofluorescence in mammalian cells

Transfected cells were fixed with 4% paraformaldehyde (PFA) two days post transfection and stained with rabbit-anti-HA (1:1000) and AlexaFluor goat-anti-rabbit 568 (Invitrogen, 1:2000). Cells were examined with a Zeiss LSM 710 confocal microscope using argon and neon lasers and a 63x oil immersion lens.

#### Immunoblotting

Cells were lysed in a buffer containing 20 mM HEPES, pH 7.4, 150 mM NaCl, 0.5% triton X-100 and proteinase inhibitors.

Liver and spleen were homogenized using a motor pestle in a buffer containing 250 mM sucrose, 1 mM EDTA, 10 mM Tris-HCl pH 7.4, 3X protease inhibitor cocktail, on ice. After centrifugation, the supernatant was further centrifuged at 20,000g for 20 minutes at 4°C. The pellet, containing membrane proteins, was solubilized in a buffer containing 150 mM NaCl, 1 mM EDTA, 20 mM HEPES, pH 7.4, 2% Triton-X, 3X protease inhibitor, and sonicated for 10 seconds to ensure complete lysis.

Lysates were separated on a 12% SDS-PAGE gel and then transferred to a nitrocellulose membrane (BioRad). Membranes were blocked with 5% nonfat milk in phosphate buffered saline with 0.05% Tween-20 (PBST) for one h, and then incubated overnight at 4°C with primary antibody in 5% non-fat milk in PBST (1:1000 dilution for all antibodies, except for HRG1 purified antibody: 1:100). After three washes in PBST, blots were incubated with horseradish peroxidase conjugated secondary antibody in 5% milk in PBST (1:10,000 dilution) for one h at room temperature. Blots were washed again three times in PBST, and then developed with Pico or Femto ECL reagents (Pierce).

#### Embryonic viability and brood size assay

Synchronize L1 larval stage worms were placed on RNAi bacteria seeded NGM plates to allow development to young adults. Five young adults were transferred to a new 35 mm RNAi plate, allowed to lay eggs for 24 h, then transferred to a new 35 mm RNAi plate. The numbers of hatched larvae and unhatched eggs were counted 24 h after the adults were removed from the plates. This process was repeated for five days till the hermaphrodites exhausted their self-sperm.

#### Fluorescence heme quantification

WT, QKO and IQ6123 (*QKO; vha-6p::hHRG1::mCherry*) worm strains were maintained on 10-cm NGM agar plates seeded with OP50 *E. coli* at 20 °C. Gravid P0 adults were bleached, and synchronized F1 embryos were allowed to hatch overnight in M9 buffer at 20 °C. Synchronized L1 larvae were transferred to NGM plates seeded with the heme-deficient *E. coli* strain RP523 supplemented with 50 μM heme and grown to the young adult stage at 20 °C. Worms were collected and washed three times with M9 buffer to remove residual bacteria.

Approximately 5,000–7,000 young adult worms per sample were lysed in 20 mM HEPES (pH 7.4), 150 mM NaCl and 0.5% Triton X-100 using Lysing Matrix C beads (MP Biomedicals) and a FastPrep-24 beadbeater (MP Biomedicals). Lysates were centrifuged at 11,000 × *g* for 3 min, followed by a second centrifugation at 11,000 × *g* for 15 min, and the resulting supernatants were collected. Total protein concentration was determined using the Bradford assay.

Heme was quantified using an oxalic acid extraction-based fluorescent assay. Briefly, 25 μl of lysate was mixed with 475 μl of 2 M oxalic acid and divided equally between two tubes. One tube was heated at 95 °C for 45 min to convert heme to fluorescent protoporphyrin IX (PPIX), whereas the paired sample was incubated at room temperature for 45 min to determine background fluorescence. After cooling to room temperature, 100 μl of each sample was transferred in duplicate to a black 96-well microplate. Fluorescence was measured at 400-nm excitation and 662-nm emission. Fluorescence from the non-heated samples was subtracted from the corresponding heated samples. Heme concentration was determined using a heme standard curve ranging from 0.1 to 100 pmol per assay tube and normalized to total protein content. Data were analyzed and plotted using GraphPad Prism. Statistical significance was determined by one-way analysis of variance (ANOVA).

#### ZnMP fluorescence assay

WT, QKO and IQ6131 (*QKO; vha-6p::whHRG1::EGFP*) worm strains were maintained on 10-cm NGM agar plates seeded with OP50 *E. coli* at 20 °C. Gravid P0 adults were bleached, and synchronized F1 embryos were allowed to hatch overnight in M9 buffer at 20 °C. Synchronized L1 larvae were transferred to NGM plates seeded with the heme-deficient *E. coli* strain RP523 supplemented with 100 μM heme and grown to the L4 stage at 20 °C. Worms were collected and washed three times with M9 buffer to remove residual bacteria.

Worms were incubated in mCeHR-2 medium containing 50 μM zinc mesoporphyrin IX (ZnMP) and 1.5 μM heme for 45 min at 15 °C. Following incubation, worms were washed with M9 buffer to remove excess ZnMP. For fluorescence imaging, worms were immobilized on 2% agarose pads containing 10 mM levamisole and imaged using a Nikon Ti2 epifluorescence/DIC microscope. Images were processed using Fiji (ImageJ), and worms were digitally straightened before quantification of mean ZnMP fluorescence intensity. Image quantification was performed using R. Data were analyzed and plotted using GraphPad Prism. Statistical significance was determined by one-way analysis of variance (ANOVA).

#### Immunofluorescence of human duodenum and HIOs

Generation of Human Intestinal Organoids (HIOs) from human pluripotent stem cells (hPSC)s was described previously^92^. Differentiated HIOs were maintained in media containing EGF, Noggin, and R-spondin (ENR media) in 60 μl Matrigel (8 mg/ml). HIO microinjections were performed under microscopic guidance with the aid of thin wall glass capillaries (TW100F-4, World Precision Instruments) after shaping them with a P-30 micropipette puller (Sutter Instruments). After the microinjection, the HIO culture media was carefully aspirated, and the wells were rinsed with sterile PBS and maintained in ENR media for the remainder of the experiment(s).

Immunofluorescence staining was performed as described previously^93^. Frozen tissue sections were cut at 7 μm thickness and fixed with 10% formalin for 10 minutes, permeabilized with 0.5% Triton X-100 for 15 minutes, blocked with 3% milk for 1 h, and then incubated with antibodies for human HRG1 (1:200-1:500) and epithelial marker E-Cadherin (1:500, Invitrogen) overnight. Confocal images were taken using an Olympus FV500 system.

#### RNA in situ hybridization using RNAscope

Mouse intestine samples were prepared and fixed with 2% formaldehyde in PBS. RNAscope was performed on the Kawamoto film using the RNAscope multiplex fluorescent V2 assay kit (Advance Cell Diagnostics) as previously described^94^. Fluorescence for *Hrg1* RNA staining (Cat#585041-C2), HRG1-tGFP, and DAPI were visualized and captured using a Nikon W1 spinning disk confocal microscope with 0.2 µm steps and a 60x oil objective. Images were denoised and deconvoluted using the Nikon NIS-Elements software.

#### Generation of anti-TurboGFP antibody

The TurboGFP coding sequence was cloned into the pET28a expression vector to generate an N-terminal 6×His-tagged fusion protein. The construct was transformed into *Escherichia coli* BL21(DE3) cells for recombinant protein expression. A single kanamycin-resistant colony was inoculated into Luria–Bertani (LB) medium supplemented with 50 μg/ml kanamycin and cultured overnight at 37 °C. The overnight culture was diluted to an OD600 of 0.1 and grown to an OD600 of 0.6–0.8. Recombinant protein expression was induced with 0.5 mM IPTG for 18 h at room temperature. Cells expressing 6×His-TurboGFP were harvested and lysed, and the recombinant protein was purified using Ni-NTA resin and eluted with an imidazole-containing buffer according to the manufacturer’s instructions.

Purified 6×His-TurboGFP was submitted to Thermo Fisher Scientific for custom rabbit polyclonal antibody production. The resulting antibody was affinity-purified using CNBr-activated Sepharose 4B beads (Cytiva, 17-0430-01). Acidic, basic and sodium thiocyanate elution fractions were collected and evaluated by western blotting for TurboGFP reactivity. The acidic and basic fractions were subsequently combined and used for downstream experiments.

#### Immunofluorescence imaging of mouse intestine by STED microscopy

WT and G/G male mice were injected with two doses of EPO (200 U) 24 hours apart. Twenty-four hours after the second dose, intestinal tissues were harvested and flushed with 12.5× protease inhibitor in 1× DPBS before fixation. Approximately 1-cm segments of the duodenum, jejunum, and ileum were fixed in 4% paraformaldehyde, embedded in 4% low-melting-point agarose, and sectioned at 100 μm using a vibratome (Leica VT1200S). Sections were permeabilized, quenched, and blocked before incubation with rabbit anti-tGFP antibody (1:50) in TX buffer (0.2% gelatin, 300 mM NaCl, and 0.3% Triton X-100) for 40 hours at 4°C. Sections were then incubated with anti-rabbit Alexa Fluor 633 (1:500) (Invitrogen #A21071) and WGA-Alexa Fluor 594 (3 μg/mL) (Invitrogen #W11262) in TX buffer for 24 hours at 4°C. Sections were washed with TX buffer and 1× PBS, mounted in Fluoromount containing DAPI, and imaged using an Abberior STED microscope.

Images were analyzed using FIJI (ImageJ). The raw integrated density of HRG1-GFP in whole cells was measured by drawing a region of interest (ROI) around the WGA-positive cell area. The raw integrated density of HRG1-GFP at the apical membrane was measured by drawing an ROI around the apical membrane. Mander’s colocalization coefficient was calculated on the whole cell ROI using the BIOP/JACoP plugin.

#### Flow cytometry

Erythroid precursor populations from bone marrow (BM) and spleen were characterized by flow cytometry analysis. Cell suspensions were washed and incubated for 10 minutes on ice in PBS containing 5% FBS and 0.1 μg of the following anti-mouse antibodies: anti-Ter119-APC/eFluor780 (Invitrogen, 47-5921-82), anti-CD44-PE/Cy7 (BioLegend, 103030). Lineage (Lin) markers were stained using PE-conjugated anti-Gr-1 (Invitrogen, 12-5931-83), anti-CD4 (Invitrogen, 12-0041-82), anti-CD45R (Invitrogen, 12-0452-83), and anti-CD8a (Invitrogen, 12-0081-83). Data acquisition was performed using Aurora3 (Cytek) instrument, and analyzed with FlowJo software (Tree Star, Ashland, OR). Dead cells were removed using 7-AAD (eBioscience, 00-6993-50) staining.

For fluorescence-activated cell sorting (FACS), BM cells from tibias and femurs together with half of the spleen were prepared, washed, and stained for 15 minutes on ice with 0.1 μg of anti-mouse antibodies: anti-Ter119-APC/eFluor780 (Invitrogen, 47-5921-82), anti-CD44-eFluor450 (Invitrogen, 40-0441-82), and PE-conjugated antibodies against lineage markers (Gr-1, CD4, CD8a; Invitrogen, 12-5931-83, 12-0041-82, 12-0081-83, respectively). Populations II to IV of erythroblasts were sorted in a single tube for downstream applications using an Aria II cell sorter (BD Biosciences).

Flow cytometry gating strategy for erythroid precursor maturation was adapted from Liu et al^95^. In summary, cells were first separated by FSC and SSC parameters, excluding debris. Singlets were then identified through FSC-H versus FSC-A plotting. Next, dead cells were excluded using 7-AAD, lineage-positive cells (CD4, CD8, Gr1, and B220) were removed, and Ter119-positive and -negative fractions were defined using Lin/Ter119 staining. Within this framework, Ter119^medium^-CD44^high^ cells correspond to population I (proerythroblasts). Ter119^high^ cells were subsequently subdivided into populations II–V according to CD44 levels and forward scatter (FSC-A), which reflects cell size. During erythroblast maturation, both CD44 expression and cell size progressively decrease. HRG1-tGFP-positive cells were gated from each erythroblast population (II to V).

#### Immunoblotting of mouse intestinal tissues

Prior to the experiment, mice received an intraperitoneal injection of 200 U of erythropoietin (EPO) on day one, followed by a second injection of 200 U on day two. On day three, mice were fasted for 8 h before sacrifice. The gastrointestinal tract from WT mice was dissected from the stomach to the rectum and immediately placed on ice to minimize protein degradation. Distinct intestinal segments were collected: the duodenum (first 1 cm after the stomach), distal jejunum (1 cm segment located ∼25 cm from the stomach), ileum (1 cm segment located 1 cm before the cecum), and proximal colon (first 1 cm after the cecum). Each segment was flushed with ice-cold DPBS containing a 3× concentration of protease inhibitor (Roche, cat#4693132001). For each intestinal section, one-third of the tissue was placed in protein lysis buffer (20 mM HEPES, pH 7.4, 150 mM NaCl, 0.5% Triton X-100, and 3× protease inhibitor) and homogenized on ice using a motorized pestle (designated as *total*). The remaining two-thirds were gently scraped with a sterile coverslip to collect the mucosal layer (designated as *scraping*), while the residual tissue after scraping was collected separately (designated as *remaining*). Both fractions were homogenized in the same lysis buffer on ice. Protein lysates were clarified by centrifugation at 11,000g for 15 minutes at 4°C. Equal amounts of protein (50 µg) were resolved on 12% SDS-PAGE gels and transferred to nitrocellulose membranes (Bio-Rad). Membranes were blocked for one h at room temperature in 5% nonfat milk in PBST (PBS with 0.05% Tween-20) and incubated overnight at 4°C with primary antibodies diluted in 5% milk/PBST (rabbit-anti-HRG1 antibody was diluted at 1:100). After three PBST washes, membranes were incubated for one h at room temperature with HRP-conjugated secondary antibodies (1:5000 in 5% milk/PBST), washed again, and developed using Femto ECL reagents (Pierce). Signals were detected using an Azure imaging system, and band intensities were quantified with ImageJ.

#### Heme iron (HI) and non-heme iron (NHI) quantification

HI and NHI in mouse blood were extracted as previously described^32^. Briefly, 50 µL mouse blood was extracted with 200 µL of EA (ethyl acetate: glacial acetic acid = 4:1), vortexed for one minute and centrifuged at 800g for 2 minutes to separate the organic and aqueous phase. The extraction step was repeated twice till the organic phase was clear. For ^59^Fe labeled blood, HI (organic phase) and NHI (aqueous phase) were determined by counting with Hidex AMG gamma counter (LabLogic Systems, efficiency ∼27%) to determine the ratio of [^59^Fe] heme and ^59^Fe (∼ 90% as [^59^Fe] heme).

For non-labeled blood, HI was measured by the pyridine hemochromogen spectra method^96^.The pyridine reagent mix was prepared by adding 6 mL of pyridine and 3 mL of 1 M NaOH to 19 mL of H_2_O in a glass container. The oxidize spectrum was recorded by mixing 35 µL of organic extraction and 17 µL of 15 mM K_3_Fe(CN)_6_ with 1 mL of pyridine reagent mix in a quartz cuvette and the absorbance read from 400 nm to 700 nm (Agilent, Cary 5000 UV-Vis-NIR). The reduced spectrum of the same sample was recorded after adding a few crystals of powdered Na_2_S_2_O_4_ to the mixture. HI concentration was calculated by subtracting the absorbance readings at 541, 556 and 575 nm in the oxidized spectrum from the corresponding readings in the reduced spectrum to get ΔA540, ΔA556 and ΔA575, using the extinction coefficients 20.7/mM for ΔA540 ((ΔA556 -ΔA540) / 20.7) and 32.4/mM for ΔA575 ((ΔA556 -ΔA575) / 32.4), and multiplied by the dilution factor of each sample (30.06 or (1000 + 35 + 17) / 35) and averaging the two results. NHI was extracted by digesting 50 µL mouse blood in 500 µL of 3 M HCl with 10% Trichloroacetic acid (TCA) at 65°C for 20 h, centrifuging at 12,000g for 2 minutes and collecting the supernatant. To quantify NHI, 10 µL supernatant was added to 200 µL chromogen reagent solution (0.1 mg/mL bathophenanthrolinedisulfonate (BPS), 0.1% thioglycolic acid, 2.25M sodium acetate), left for 10 minutes and the absorbance read at 535 nm. The NHI in blood samples was calculated by using a standard curve plotted from FeCl_3_ solutions of known concentrations.

#### RNA sequencing (RNAseq)

Male C57BL/6 mice of both WT and *Hrg1*-KO at the age of six to twelve weeks were used for RNAseq analysis. For vehicle control, heme- and iron-treated group mice, two doses of 200U EPO were injected at 48 h and 24 h prior to treatment, respectively. Mice were then fed by oral gavage with 100µL per 25g body weight of DPBS (Gibco), mouse blood or 1.16 mM iron citrate (equivalent to non-heme iron concentration in mouse blood) as vehicle, heme or iron treatment, respectively. Mouse intestinal tissues were harvested as described above. Total RNA was extracted using TRIzol lysis reagent (Invitrogen). A total of 96 samples were sequenced using Illumina’s Novaseq platform (Novogene), with three biological replicates for each genotype, tissue and treatment. Paired-end 150bp reads were sequenced to acquire 30M reads per sample and checked by FastQC, version 0.12.1. The reads were aligned to the mouse reference genome mm39 (UCSC) using STAR alignment (v2.7.11b). Differentially expressed genes (DEGs) were identified using DESeq2 (v1.44.0) in R (v4.4.1). Heatmaps of gene expression were plotted using the ComplexHeatmap package (v2.24.1).

#### ^59^Fe heme intestinal absorption in mice

^59^FeCl_3_ (U.S. Department of Energy Isotope Program, 36.56 mM FeCl_3_ (FeCl_3_ + ^59^FeCl_3_) in 2.5M HCl) for injection into a 25g donor mouse was prepared by mixing 45µL FeCl_3_ (FeCl_3_ + ^59^FeCl_3_) with 16.5 µL 1M sodium citrate and 118.5 µL 1M Tris (final pH of the mixture was ∼ 6.7). To generate ^59^Fe-labeled blood, adult donor mice were fed a 2 ppm iron diet in Inovive cages for three weeks prior to the heme-iron absorption experiment. After one week on 2 ppm diet^32^, mice were injected intraperitoneally once per day for two consecutive days with 50 mg/kg of phenylhydrazine (PHZ, Sigma Aldrich) to induce anemia. Two h after the last PHZ dose, donor mice were injected intraperitoneally with 180 µl / 25g body weight of radiolabeled ^59^Fe-citrate (9 mM,∼50 million cpm). Eleven days later, donor mice were anesthesized (10% Ketamine with 5% Xylazine), and whole blood was collected by cardiac puncture using a syringe and stored in Eppendorf tubes with 10 µL 0.5M EDTA. The HI and NHI content of ^59^Fe-labeled blood was determined as described above. Non-heme iron absorption solution was prepared by adding ^59^FeCl_3_ (equals to the total cpm of non-heme ^59^Fe in labeled RBCs) to non-labeled mouse blood.

Two days before the heme-iron absorption experiment, recipient mice (male C57BL/6, eight weeks old) were injected intraperitoneally once per day for two consecutive days with 200U EPO to induce HRG1 expression. The recipient mice were then starved for 16 h prior to the heme-iron absorption experiment. For heme treatment, 100µL of ^59^Fe-labeled blood per 25g body weight was administered to the recipient mice by oral, intragastric gavage. Non-labeled mouse blood mixed with an equal amount of non-heme ^59^Fe was fed to the recipient mice as iron treatment controls. The recipient mice were allowed free access to food until the end of the experiment. The amount of whole-body radioactivity was measured immediately after gavage and again just before sacrifice using a Hidex Triathler Becquerel finder (LabLogic Systems) to confirm equal administration of ^59^Fe-labeled blood and ^59^Fe. At 24 h post gavage, mice were sacrificed, and all organs and tissues were collected in separate tubes. The intestinal segments were collected by flushing with DPBS (Gibco) and sectioned as described above, except that the entire jejunum and colon was collected for measurement. Radioactivity for separate organs and tissues was recorded on a Hidex AMG gamma counter (LabLogic Systems).

#### Quantification and statistics

All data are presented as mean ± the standard error of the mean (SEM) from three biological independent experiments unless otherwise specified. Statistical significance was determined using the Student’s t-test (when comparing two experimental groups) or one-way ANOVA with GraphPad Prism (v10.00, GraphPad Software). A *p*-values < 0.05 was considered statistically significant. ns, not significant; *, *p* < 0.05; **, *p* < 0.01; ***, *p* < 0.001, ****, *p* < 0.0001.

