## Supplemental Table 1 for "Functional adaptation of HRG1 as an intestinal heme transporter"

**Table S1** RNAi depletion of trafficking factors in *C. elegans* alters hHRG1 and CeHRG-1 abundance and trafficking.

| GENE | NAME | hHRG1-EGFP | CeHRG-1-mCherry |
|---|---|---|---|
| **Y6B3A.1** | ***agef-1*** | **Decreased** | **Decreased** |
| **T20G5.1** | ***chc-1*** | **Decreased** | **Increased; Mislocalized** |
| **T21H3.3** | ***cmd-1*** | **Decreased** | **Increased; Mislocalized** |
| **Y57G11C.24** | ***eps-8*** | **Decreased** | **Increased** |
| **C01G8.5** | ***erm-1*** | **Decreased** | **Decreased** |
| **Y54G11A.10** | ***lin-7*** | **Increased** | **Increased; Mislocalized** |
| **C39F7.4** | ***rab-1*** | **Decreased** | **Increased; Mislocalized** |
| **ZK180.4** | ***sar-1*** | **Decreased** | **No change; Mislocalized** |
| **Y113G7A.3** | ***sec-23*** | **Decreased** | **No change; Mislocalized** |
| **F12F6.6** | ***sec-24.1*** | **Decreased** | **No change** |
| **F55A11.2** | ***syn-3*** | **Decreased** | **No change** |
| **R10E11.8** | ***vha-1*** | **Decreased** | **Increased** |
| **F46F11.5** | ***vha-10*** | **Increased** | **Increased** |
| **T01H3.1** | ***vha-4*** | **Decreased** | **No change; Mislocalized** |
| **C17H12.14** | ***vha-8*** | **Decreased** | **No change; Mislocalized** |
| **ZK970.4** | ***vha-9*** | **Decreased** | **No change; Mislocalized** |
| **B0361.10** | ***ykt-6*** | **Increased** | **No change** |
| **Y25C1A.5** | ***copb-1*** | **Decreased** | **Increased** |
| **F59E10.3** | ***copz-1*** | **Decreased** | **No change; Mislocalized** |
| **F38E11.5** | ***copb-2*** | **Decreased** | **No change; Mislocalized** |
| **T14G10.5** | ***copg-1*** | **Decreased** | **No change; Mislocalized** |
